# Serving Rescoring, Localization and Quantification on One Table with Oktoberfest

**DOI:** 10.64898/2026.12.18.775167

**Authors:** Wassim Gabriel, Cemil Can Saylan, Victor-George Giurcoiu, Omar Shouman, Petra Navarčíková, Armin Soleymaniniya, Mathias Wilhelm

## Abstract

Rescoring with predicted peptide properties increases peptide identifications, yet getting from spectra to localized modification sites and quantities still requires several separate tools. Here, we present Oktoberfest 1.0, which extends data-driven rescoring to several candidate peptides per spectrum with accompanying quantification from precursor to protein level. This enables rescoring and quantification of chimeric spectra, merging of results from several search engines and localization of phosphorylation sites. Across 14 species, merged rescoring of MSFragger and Sage results identified a median of 48% more peptide spectrum matches (PSMs) than both search engines without prediction-based rescoring, and 9% and 25% more than rescoring MSFragger or Sage results alone, at an entrapment false discovery proportion close to the nominal 1%. Applied to synthetic phosphopeptides with known sites, Oktoberfest localized more sites than four established tools at an actual false localization rate of 1%, and its estimate of this rate held for each residue. Label-free quantification with settings derived from the data and an intensity drift correction reached the lowest error among public ProteoBench submissions for a Q Exactive data set. A new web interface makes the workflow available without a local installation. Oktoberfest 1.0 is freely available at https://github.com/wilhelm-lab/oktoberfest and https://prosit.wilhelmlab.org.

## 1 Introduction

Assigning peptide sequences to tandem mass spectra remains a central step in computational proteomics. For this purpose, database search engines score each spectrum against peptides from an in silico digest of the proteins expected in the sample, and the target-decoy approach is used to estimate the false discovery rate (FDR) of the resulting peptide spectrum matches (PSMs)^1^. Each search engine score captures a different aspect of PSM quality^2^, and combining several scores with peptide characteristics such as mass or length increases the number of PSMs at 1% FDR^3^. Rescoring tools learn this combination, either with Bayesian models such as PeptideProphet^4^ or with semi-supervised classifiers such as Percolator^3^ and mokapot^5^.

Recently, predicted peptide properties have made rescoring more effective^6^. Features derived from predicted fragment ion intensities^7–9^ or retention times^7,9,10^ increase the number of PSMs, particularly in workflows with a large search space such as proteogenomics, metaproteomics or immunopeptidomics^6^. Several tools offer such rescoring, and they cover different parts of the analysis. MSBooster^11^ rescores chimeric spectra from MSFragger within FragPipe, whereas MS²Rescore^12^ and inSPIRE^13^ rescore the results of several search engines, one engine at a time^14^, and can retain more than one PSM per spectrum.

We previously developed Oktoberfest as an open-source pipeline for rescoring, predicted spectral library generation and collision energy (CE) calibration^15^. It yielded up to 3-fold more immunopeptides in timsTOF data^16^ and has since supported bacterial^17^ and plant proteomics^18^, the validation of identifications transferred between batches^19^, biological studies such as of the SAGA complex^20^, and timsTOF rescoring pipelines^21^. It has also been used to build spectral libraries for metaproteomics^22^ and as a reference when assessing decoy quality^23^ and new prediction tools^24^. Oktoberfest is agnostic to the search engine and to the prediction model. Through Koina^25^, it accesses Prosit models for modified, cross-linked and timsTOF peptides and for alternative fragmentation methods, as well as AlphaPeptDeep and MS²PIP models^8,9^, so that developers can test new models and users can apply them within the same pipeline.

Like most rescoring tools, Oktoberfest scored each PSM independently of the other candidates of its spectrum. This did not account for three related cases in which a spectrum has several PSMs. First, a data-dependent acquisition (DDA) spectrum often contains the fragments of more than one co-isolated peptide^26^, so that several PSMs of a spectrum can be correct. Second, search engines report partly different candidates for the same spectrum, and combining them requires scores that are comparable between engines. Third, a modified peptide can have several possible site assignments that share most fragment ions. Localization tools score the site-determining ions^27–31^, but their false localization rate (FLR) estimates are usually validated over all sites together, not separately by residue or for sites with an adjacent S, T or Y residue, where localization is most difficult. In addition, rescored identifications had to be exported to separate tools for quantification, whose mass tolerance, match-between-runs (MBR) window and normalization depend on the instrument.

Here, we present Oktoberfest 1.0, which extends data-driven rescoring to several candidate peptides per spectrum and scores them in relation to each other. It rescores all candidates of chimeric spectra, merges the candidates of several search engines into one rescoring, and localizes phosphosites by letting all site assignments of a peptide compete. The resulting identifications and site assignments can be filtered by accurate FDR and FLR estimates. Furthermore, it quantifies precursors, peptides and protein groups from the rescored identifications, with settings derived from the data. A new web interface makes the workflow available without a local installation, on a public server or locally for confidential data. We evaluate each addition against a ground truth: entrapment databases for FDR control, synthetic phosphopeptides with known sites for localization, and the ProteoBench benchmark for quantification.

## 2 Experimental Section

### 2.1 Software Versions and Web Server Architecture

All analyses used Oktoberfest (https://github.com/wilhelm-lab/oktoberfest, MIT license)^15^, cited here as version 1.0 (released with spectrum_fundamentals 1.1.0 and spectrum_io 1.0.1; architecture in Supplementary Figure S1). The results were produced with development versions whose functionality is contained in that release; the commits are listed with the deposited code. Fragment intensities and retention times were predicted through the Koina server (koina.wilhelmlab.org)^25^. The web server (https://prosit.wilhelmlab.org; architecture in Supplementary Figure S2a) runs the same Oktoberfest code as a local installation. The analyses reported here were run with local installations, not on the public server.

### 2.2 Multi-Engine Rescoring and FDR Assessment by Entrapment

#### Data

We used the DDA data of 102 species from Müller et al.^32^ (PXD014877), 356 raw files. Fifty raw files of the public upload contained no instrument data; the authors provided intact copies, of which 49 could be converted. Raw files were converted to peak-picked mzML with ThermoRawFileParser 1.4.2^33^. Each species was searched against its UniProt reference proteome with common contaminants and reversed decoys (Supplementary Data S1). *Sus scrofa* was searched with seven of its eight raw files and *Mycoplasma* against a genus-wide database.

#### Database searches

Spectra were searched with MSFragger 4.2^34^ in DDA+ mode^35^ and with Sage 0.14.6^36^ in chimeric wide-window mode, the equivalent of DDA+. Both engines reported up to five candidates per spectrum. Settings were matched between the engines, with peptide length 7 to 30, precursor and fragment tolerance 20 ppm, carbamidomethylation of cysteine as fixed and oxidation of methionine as variable modification, and decoys taken from the FASTA file (all search parameters in Supplementary Data S2). The 102-species searches used non-specific cleavage, which adds peptides that a tryptic search misses (Supplementary Data S1). For the entrapment databases the engines searched without digestion, so that every database entry is one peptide. Databases that are too large for a single search were split and the results combined (Supplementary Notes).

#### Rescoring with peak subtraction

The candidates of all ranks were annotated with b and y ions at 20 ppm. Intensities were predicted with Prosit_2020_intensity_HCD^37^ and retention times with Prosit_2019_irt^7^. The CE was calibrated per run over normalized collision energies 19 to 49, and predicted retention times were aligned to the observed ones with a spline model. With chimeric peak subtraction, each observed peak that several candidates of a spectrum match is assigned to one of them. The candidates of a spectrum were ranked once by their spectral angle on the ions whose observed peak no other candidate of the spectrum matches. Each shared peak was assigned to the highest-ranked candidate that matches it. For all other candidates, this peak counts as not observed, and their intensities are scaled to the most intense remaining peak. Spectra with one candidate are unchanged. Percolator 3.06.2^38^ was run with target-decoy competition at 1% test and training FDR, trained on at most 500,000 PSMs.

#### Merging search engines

The results of each engine were first rescored separately, with prediction-based features only. In the merged rescoring, the candidates of both engines were combined per spectrum and duplicates were kept once, a candidate being defined by raw file, scan, modified sequence and precursor charge. Engine scores were left out of all rescorings of this section, because in the merged rescoring they are missing for the candidates of the other engine and are not comparable between engines.

#### Candidates per spectrum and shared peaks

Candidates per spectrum before rescoring were counted from all PSMs scored by Percolator in the merged rescoring of the 102 species, without a q-value threshold. Shared fragment peaks were measured for 15 species with one raw file, chosen to span 2% to 40% of identified spectra with two or more identifications. For these, the target PSMs at 1% FDR of the merged rescoring were annotated and predicted again with the same code, configuration and CE. A matched peak is an annotated ion with an observed intensity, and a peak is shared if ions of two or more PSMs of the same spectrum match the same observed m/z. Peak subtraction was applied among these PSMs, and the spectral angle was calculated before and after.

#### Entrapment databases

For 14 of the species we built peptide-level entrapment databases following FDRBench^39^ (Supplementary Table S1): seven species with one raw file, five with eight and two with nine. Every semi-tryptic peptide of a proteome (at least one tryptic terminus, cleavage after K or R but not before P, at most two missed cleavages, 7 to 30 residues, isoleucine replaced by leucine) became one database entry; each distinct sequence was kept once, with its first five proteins. Each target received one entrapment twin with shuffled interior residues and unchanged termini, and every entry one decoy with reversed interior. Peptides that occur only in contaminant proteins became entries without twins. The shuffle of a twin was seeded per sequence (seed 2; CRC32 of the seed and the sequence), so that rebuilding a database gives the same twins. Decoys keep both termini, like the twins, because a full reversal would move the tryptic C-terminal residue to the N-terminus and would not be a valid null for peptides with tryptic ends. Decoys that collided with another entry received a shuffled interior (Supplementary Notes). The entrapment search space was restricted to semi-tryptic peptides because a non-specific search of the doubled databases was not feasible in time and memory. To measure the variation of the false discovery proportion (FDP) estimate between entrapment databases, the databases of five species with one raw file (*Sulfolobus acidocaldarius*, *Methanocaldococcus jannaschii*, *Escherichia coli*, *Akkermansia muciniphila* and *Bifidobacterium adolescentis*) were rebuilt with seeds 1 and 3 to 6 and searched with Sage as above; the Sage results were also rescored with Oktoberfest as in the merged rescoring, with Sage alone.

#### FDP estimation and identification gains

Identifications were accepted at 1% q-value, and the FDP was estimated with the paired estimator^39^. Peptide sequences were compared without modifications and with isoleucine as leucine. Target identifications are target and contaminant entries; entrapment identifications are those whose proteins are all twins; decoys are those whose proteins are all decoys. In the paired estimator,

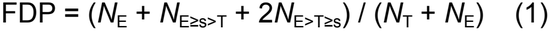

where *N*_T_ and *N*_E_ are the accepted target and entrapment identifications, *s* is the score threshold for acceptance, *N*_E≥s>T_ counts accepted entrapment identifications whose paired target is not accepted, and *N*_E>T≥s_ those whose paired target is accepted with a lower score. At peptide level each sequence is represented by its best PSM. Identification gains are given relative to the union of two baselines at 1% FDR: MSFragger with Percolator, run on all raw files of a species together, and Sage with its own q-values, accepted within each database chunk (Supplementary Notes). For the gains, PSMs were matched by raw file, scan and peptide sequence, and peptides by sequence.

#### Comparison with the original publication

Peptides of the original publication^32^ were taken from the MaxQuant evidence tables of its search, as provided by the authors (tryptic search, 1% PSM and protein FDR). Only identifications by MS/MS were used: entries from reversed sequences and contaminants and identifications transferred by MBR were left out. The comparison covers 101 species; *Mycoplasma* was excluded (Supplementary Notes). For a few species the raw files used here differ from those of the original search, and the comparison is therefore made per species and not per raw file.

### 2.3 Phosphosite Localization and FLR Estimation

#### Data and ground truth

Three sets of synthetic phosphopeptides with known sites were used. The perm set of ProteomeTools^40,41^ consists of pools in which every phosphopeptide is present with each possible single phosphorylation of its S, T and Y residues (36 raw files), and the imp set consists of pools with mixed pS, pT and pY sites (112 raw files) (PXD070496). PXD000138^42^ comprises 96 libraries measured on an Orbitrap Velos (96 HCD raw files); each library holds the variants of one seed phosphopeptide in which the phosphorylated residue and its two neighbors vary, and the true site of every library peptide is the site position of its seed, as in the authors’ classification. PSMs were matched to the ground truth by pool and peptide sequence; sequences that occur more than once in a pool were excluded. In PXD000138, a peptide with another S, T or Y next to its phosphosite has a partner in the same library in which the two residues are swapped. A spectrum of the partner can be identified as the labeled peptide with the phosphate on the neighboring residue. We therefore removed, for all tools, 2,397 spectra whose own fragment ions contradict the label. The rule uses only observed peaks and theoretical fragment masses, without predictions or scores (Supplementary Notes). Results with and without these spectra are in Supplementary Table S2.

#### Search and rescoring

Spectra were searched with MSFragger 4.0^34^ (fully tryptic, up to three missed cleavages, best PSM per spectrum) and rescored with Oktoberfest using Prosit_2024_intensity_PTMs_gl and Prosit_2024_irt_PTMs_gl and Percolator 3.06.2^38^. The databases were UniProt human (reviewed, 3 January 2023) with reversed decoys for perm and imp, and IPI human v3.72 with the library sequences, as provided by the authors, for PXD000138. Phosphorylation of S, T and Y, oxidation of methionine and protein N-terminal acetylation were set as variable modifications (all search parameters in Supplementary Data S2). For rescoring, the CE of each raw file was calibrated using its best-scoring unmodified PSMs from HCD spectra, with the Prosit_2020_intensity_HCD model^37^. Fragments (b and y, charges 1 to 3) were annotated at 20 ppm, including the loss of phosphoric acid (−97.98 Da) from fragments that carry pS or pT. Retention times were aligned with a spline fitted on target PSMs below 1% FDR of a linear discriminant analysis, one point per peptide. Percolator combined the spectrum-based features and the absolute retention time difference with the search engine features.

#### Localization and scoring

For every phosphopeptide PSM of the search, without an FDR filter, all placements of its phosphorylations on S, T and Y are generated as real site candidates. Decoy candidates carry one phosphorylation on a residue that cannot be phosphorylated: one residue type is used per peptide (the first of A, G, L and V present), every position of that residue gives one decoy candidate, and the remaining phosphorylations are placed on S, T or Y. Decoy candidates are annotated with their own fragment masses, without neutral loss at the decoy site; as the models do not support phosphorylation of these residues, the decoy residue is replaced by phosphoserine for prediction, and the predicted intensities are assigned to the annotated fragments by ion type and number. All candidates are then scored in two passes. The first Percolator step is trained on the real candidates only, with features from the observed and predicted intensities of all fragments and of the modified fragments (Supplementary Notes). The weights of the three cross-validation folds are then averaged, negative weights of features that can only support a candidate are set to zero, and all real and decoy candidates are scored with these fixed weights. The localization probability of real candidate *i* is

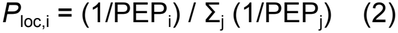

where PEP_i_ is the posterior error probability that Percolator assigns to the candidate and the sum runs over the real candidates of the spectrum. The call is the candidate with the highest probability, and Δ*P*_loc_ is the difference between the two highest probabilities. The best candidate of each spectrum is then rescored in a final Percolator run, which gives the q-values of the PSMs, and the FLR is estimated for the PSMs at 1% FDR. To compare with the site reported by the search engine, the final Percolator run was repeated with the search engine’s candidate of each PSM, with the same features and settings.

#### Site-determining ions and ambiguous calls

The first pass identifies the two best real candidates of a spectrum. The competitor of a candidate is the best candidate, or the second best for the best candidate itself; its site-determining ions are the b and y ions whose mass differs between it and its competitor. Three features are added for the second pass: the fraction of the predicted intensity of these ions that is observed, one minus the fraction of the candidate’s predicted intensity in those that are not observed, and an indicator that the candidate has no predicted site-determining ion (the other two are then set to 1). A call is flagged as ambiguous if none of the ions that distinguish it from the runner-up is observed, or if the observed ones of the runner-up carry more intensity.

#### FLR estimation

Because the decoy estimate saturates for adjacent sites, it is combined with a score-based estimate from the softmax of the candidate scores, computed separately by called residue (S, T, Y or mixed) and by whether an unmodified S, T or Y is adjacent. In the decoy estimate, each spectrum in which a decoy scores above all real candidates counts as *w* = (*n*_real_ − 1) / *n*_decoy_ expected false localizations, where *n*_real_ and *n*_decoy_ are the numbers of real and decoy candidates of the spectrum. Localizations are ranked by Δ*P*_loc_, then *P*_loc_, with ambiguous calls last, and the decoy FLR of the *k* highest-ranked calls is Σ*w* / *k*, converted to a q-value. In the score-based estimate, the error probability of a call at sharpness *m* is

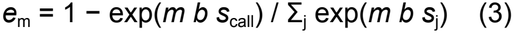

where *s*_call_ is the fixed-weight Percolator score of the called candidate, *s*_j_ are those of the real candidates of the spectrum, and *b* is the slope of the logit of the posterior error probability against the score. A larger *m* gives more weight to score differences and lowers *e*_m_. Within each group (called residue S, T, Y or mixed; adjacent or not) calls are ranked by *e*_m_, and the score-based FLR of the *k* highest-ranked calls is their mean *e*_m_, converted to a q-value. The reported value is

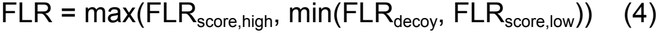

that is, the decoy estimate kept between the score-based estimates at a high and a low sharpness, with sharpness constants (high/low) of 3.0/2.0 for adjacent and 5.0/2.75 for non-adjacent calls. The constants were selected on PXD000138 as the sharpest setting for which the actual FLR stayed at or below the estimate between 0.5% and 10% in every group, and tested on the perm and imp sets, where the same held. The FLR of an ambiguous call is at least the decoy FLR estimated over the ambiguous calls alone, and calls of PSMs above 1% FDR receive no estimate. The localization score maps the estimated FLR piecewise linearly (0 to 1, 1% to 0.75, 5% to 0.5, 100% to 0).

#### Comparison with other tools

LuciPHOr2^28^ (version 2020_04_03), pyLucXor^29^ (onsite 0.0.6) and AScorePro^30^ (MPToolKit, commit d0991bc) relocalized the same rescored PSMs as Oktoberfest. They received only the peptide sequence, charge and number of phosphorylations of each PSM and the spectra of these scans, with a fragment tolerance of 0.02 Da. LuciPHOr2 and pyLucXor report a global FLR; for AScorePro the FLR was derived from the AScore p-values. PTMProphet^31^ was run within FragPipe 21.2 on its own PSMs after Percolator, filtered to 1% PSM and peptide FDR, and the estimated FLR of its best k localizations is the mean of 1 − p. Options and file preparation for all tools are given in the Supplementary Notes. All evaluations used the best PSM per spectrum at 1% PSM FDR with an unambiguous ground truth. A localization is correct if the called sites equal the true sites, and the actual FLR is the share of wrong localizations among the accepted ones. Each tool’s localizations were ranked by its own confidence, and two quantities were derived: the number of correct localizations at an actual FLR of 1% along this ranking, and the number of correct localizations and the actual FLR at the tool’s own estimated 1%.

### 2.4 Data-Guided Label-Free Quantification

#### Data and search

We used the ProteoBench^43^ DDA precursor modules for the Q Exactive (PXD028735) and the Orbitrap Astral, each with six runs of human, yeast and *E. coli* digests mixed at expected log2 ratios of 0, +1 and −2. Raw files were converted to indexed mzML with MS1 and MS2 scans and searched with MSFragger 4.2 in DDA+ mode (five candidates per spectrum) against the module’s FASTA file. Trypsin with up to two missed cleavages was used (all search parameters in Supplementary Data S2). Rescoring was as in Section 2.2, with Percolator 3.06.1, except that the fragment tolerance was estimated from the data. For this estimate, the m/z errors of matched b and y ions within 20 ppm were collected from 5,000 random target PSMs per file; their median was subtracted from all fragment m/z of the file, and the 90th percentile of the remaining absolute errors was used, capped at 20 ppm. This gave ±10.4 to 10.7 ppm on the Q Exactive and ±11.5 to 12.1 ppm on the Astral.

#### Precursor quantification

Target PSMs at q ≤ 0.01 were quantified on MS1 with FlashLFQ 2.1.4^44^, using the identified charge state and apex intensities. MBR peaks were kept at a q-value ≤ 0.05 where stated. Peaks were then filtered by identification type, intensity and apex mass error, and one peak per precursor and file was kept (Supplementary Notes).

#### Data-guided FlashLFQ settings

FlashLFQ ran with at least two isotopes per peak and without its own normalization; the precursor (modified sequence and charge) was passed as the peptide identity, so that charge states are not summed. For the MS1 tolerance, the MS1 mass error of 5,000 random identifications was measured on their most abundant isotope (Supplementary Notes), and the tolerance was set to the absolute median plus the 95th percentile of the deviations of these mass errors. For the MBR window, the median MS2 retention time of a precursor in each run was compared with its median over the runs, after removing the median deviation of each run. The window was set to the 90th percentile of these deviations, using precursors identified in at least three runs. FlashLFQ’s defaults (10 ppm, 1.5 min) are used if fewer than 100 values can be measured. The resulting values were ±5.19 ppm and 0.88 min on the Q Exactive and ±3.42 ppm and 0.039 min on the Astral; they are written to quantification/settings.json and listed in Supplementary Table S3.

#### Intensity drift correction

Run-specific drift of precursor intensities along the gradient was corrected; retention time was used only to define bins, and retention times themselves were not changed. Per run, the log2 deviation of each reference precursor’s intensity from its median over all runs was computed. These deviations were binned along the retention time in bins of a quarter of the median chromatographic peak width and smoothed over three bins. The resulting intensity correction was interpolated at the apex of every peak and removed from its log2 intensity. Reference precursors were the 75% with the lowest standard deviation of intensity across runs within each bin. For comparison, the correction was replaced by one offset per run, the median log2 ratio of its precursor intensities to those of the first run. A related retention-time-segmented normalization is implemented in NormalyzerDE^45^.

#### Peptides, protein groups and evaluation

Peptide intensities were summed over the precursors of peptides at a peptide-level q-value ≤ 0.01. Protein groups were inferred with picked-group FDR 0.9.2^46^ at 1%, using the picked protein group approach without remapping on the Percolator target and decoy PSMs, and precursors belonging to exactly one accepted group were quantified with directLFQ 0.3.3^47^ at default settings. To measure what chimeric identifications add, the same DDA+ results were rescored with rank-1 PSMs only. Search, annotation, calibration, predictions and features were reused, the PSM tables were filtered (639,085 of 1,954,688 PSMs on the Q Exactive, 701,559 of 2,897,633 on the Astral), and Percolator and the quantification were repeated with settings measured on these identifications; this is rank 1 of a DDA+ search, not a separate conventional search. Precursor tables were scored locally with ProteoBench 0.19.0 in its Custom format and compared with all public submissions to the two modules as of July 2026, which were used as deposited and not rerun. The reported measures are the number of precursors quantified in at least three runs and the median absolute log2 ratio error, global and species-weighted.

#### Comparison with fixed settings

The quantification was repeated with FlashLFQ’s default MS1 tolerance (10 ppm) and MBR window (1.5 min), and with a fixed bin width of the intensity drift correction (0.5 min); the apex mass error filter, the rescoring and all other settings were unchanged. Results with MBR differed slightly between repeated runs, so that the values of this comparison with MBR are not identical to those in Supplementary Table S3.

#### Error by type of identification

Each precursor quantified in at least three runs was assigned to one of three types. The first type was identified by rank-1 PSMs in at least three runs. The second type was quantified in at least three runs without MBR, but identified by rank-1 PSMs in fewer than three, so that it required lower-ranked PSMs. The third type was quantified in at least three runs only with MBR. The error of the first two types was taken from the result without MBR and that of the third from the result with MBR.

## 3 Results and Discussion

### 3.1 Oktoberfest Grows from a Rescoring Pipeline into an End-to-End Workflow

Since its first publication in 2023^15^, Oktoberfest has grown from a pipeline for rescoring, spectral library generation and CE calibration into a workflow that rescores, quantifies and localizes peptides from database search results (Figure 1). Its additions fall into two groups: those described in previous publications and those that are new in this version.

**Figure 1:**
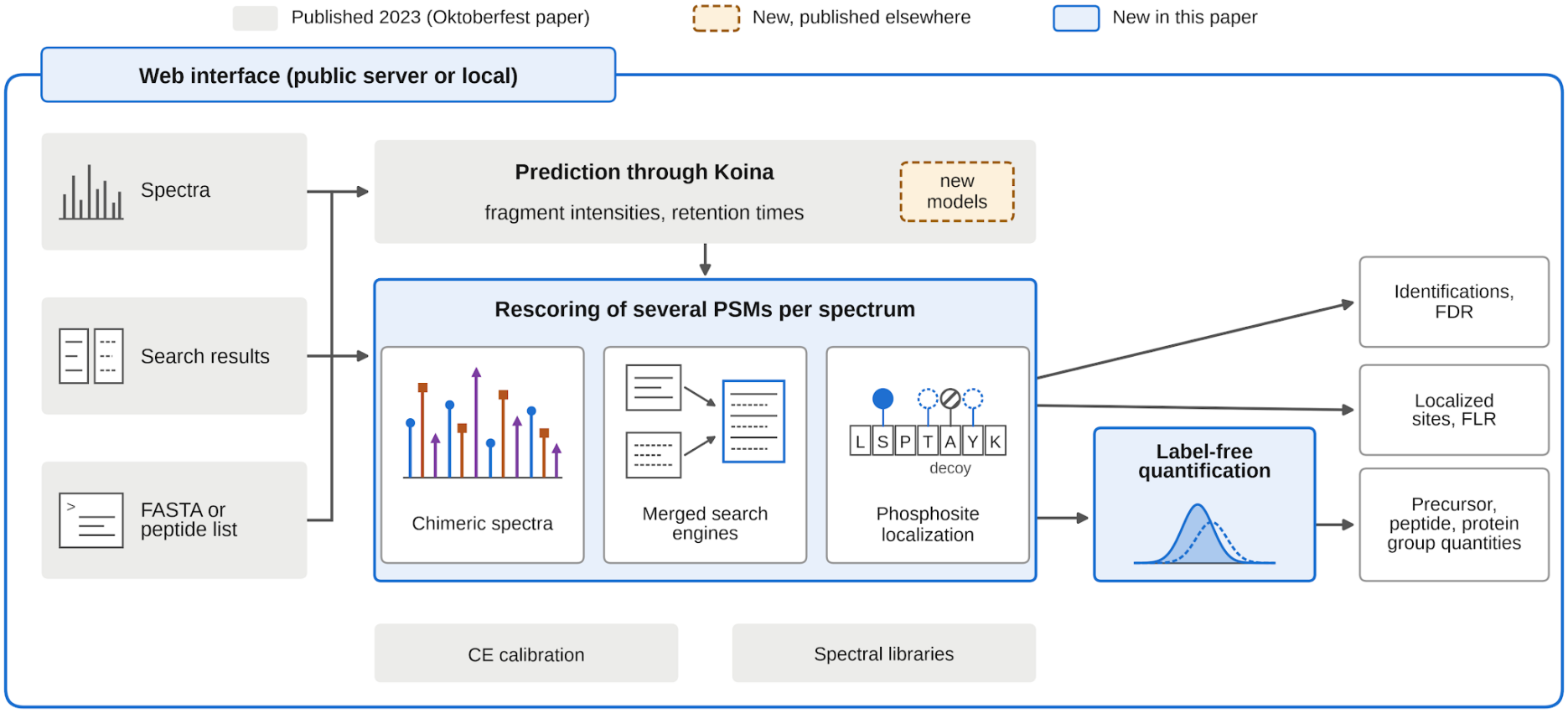
Oktoberfest Rescores Several PSMs per Spectrum and Quantifies the Identifications. Spectra and the search results of one or several search engines are combined with fragment intensities and retention times predicted through Koina. Rescoring considers several PSMs per spectrum, which covers the peptides of chimeric spectra, the candidates of several search engines and the alternative site assignments of modified peptides. The rescored identifications are quantified on MS1. Collision energy (CE) calibration and spectral library generation use the same predictions. Rescoring, CE calibration and spectral library generation are available through a web interface on a public server or in a local installation. Gray, published in 2023; amber with dashed outline, added since and published elsewhere; blue, new in this work. The detailed architecture is shown in Supplementary Figure S1.

The following additions were described in previous publications and are now fully integrated in Oktoberfest 1.0. Prosit-timsTOF^16^ extends prediction to timsTOF data, and Prosit-XL^48^ supports cross-linked peptides identified with xiSEARCH^49^. Oktoberfest further supports citrullination via Prosit-Cit^50^, lactylation via Prosit-Lac^51^ and all post-translational modifications (PTMs) via a generalized Prosit-PTM^40^ model. Prosit-MultiFrag^52^ adds fragmentation methods beyond HCD and CID together with their additional ion types. All models are hosted on the Koina server^25^, and their performance is evaluated in the respective publications.

The following additions are new in this version. Oktoberfest now reads the output of eight search engines (Sage^36^, OpenMS^53^, MaxQuant^54^, MSFragger^34^, Mascot^2^, MS Amanda^55^, xiSEARCH^49^ and Scout^56^) and four spectrum file formats (Thermo raw, mzML, timsTOF .d and hdf; Table 1), and accesses fragment intensity models of the Prosit, MS²PIP and AlphaPeptDeep families through Koina. Spectral libraries for data-independent acquisition (DIA) data can be calibrated per precursor charge. Oktoberfest now rescores all reported candidates of chimeric spectra by assigning each shared peak to the highest-ranked candidate, and it can merge the outputs of several search engines into one rescoring. For PTMs, Oktoberfest rescores modified peptides with or without localization, estimates an FLR and controls the FDR of modified PSMs separately, as described previously^40^; rescoring supports all PTMs through their UniMod ID, and site localization with FLR estimation is evaluated here for phosphorylation. Furthermore, it quantifies precursors, peptides and protein groups with FlashLFQ^44^, directLFQ^47^ and picked-group FDR^46^. Finally, users can fine-tune the available prediction models on private data sets with DLOmix (https://github.com/wilhelm-lab/dlomix) within the Oktoberfest pipeline; this workflow is evaluated elsewhere.

**Table 1:** Job Types of Oktoberfest.

| **Job type** | **Input** | **Operations** | **Output** |
|---|---|---|---|
| Collision energy calibration | Search results; spectra (Thermo raw, mzML, timsTOF .d or hdf) | Annotation; prediction over a range of collision energies; selection of the best collision energy per run, optionally per charge (for DIA) | Calibrated collision energy per run (for DIA per precursor charge); spectral angle plots |
| Spectral library generation | FASTA file or peptide list | In silico digestion; prediction of intensities and retention times | Library in msp, Spectronaut csv or dlib format; peptide list |
| Rescoring | Search results of one or more engines; spectra (with MS1 scans for quantification) | Annotation; calibration; prediction; feature calculation with peak subtraction for chimeric spectra; Percolator; optional site localization; optional quantification (FlashLFQ with data-guided settings, intensity drift correction, protein grouping) | Percolator PSM and peptide tables with q-values, with and without prediction-based features; localization probability and FLR per PSM; with quantification, precursor, peptidoform and protein group tables |
| Training data generation (transfer learning) | Search results; spectra | Annotation; export of training data (fine-tuning runs in DLOmix) | Annotated PSMs as parquet files, all and at 1% FDR, for DLOmix |

Further, Oktoberfest no longer depends on a local installation. A new web interface (https://prosit.wilhelmlab.org) offers rescoring with site localization and quantification, CE calibration and spectral library generation through forms that build and validate the required configuration, with file upload, a job queue and result download (Supplementary Figure S2; Supplementary Notes). The public server requires no login and accepts files of up to 10 GB and up to 100 GB per job, runs a job for at most 24 h and keeps results for 14 days. Each browser session lists only its own jobs, but a job and its results can be opened by anyone who has its identifier, which serves as a link for sharing. For confidential data, the same interface can be run locally with Docker Compose, by default with the public Koina server and optionally with a local Koina instance.

### 3.2 Chimeric Multi-Engine Rescoring Increases Identifications While Controlling FDR

Rescoring usually treats each spectrum as the product of a single peptide, although the isolation window of a DDA scan often contains more than one precursor^26^. To evaluate how many identifications are gained by rescoring several candidates per spectrum from two search engines, and whether the FDR remains controlled, we reanalyzed DDA data of 102 species from all kingdoms of life^32^. We searched the data with MSFragger in DDA+ mode and Sage in chimeric wide-window mode (Methods). In these modes, each spectrum is searched against all precursors in its isolation window and not only against the selected precursor, and both engines reported up to five candidates per spectrum. The searches were run without enzyme specificity to include semi- and non-tryptic peptides.

The two engines identified partly different PSMs: in their own results at 1% FDR, a median of 35% and 10% of all PSMs were identified by MSFragger or Sage alone, respectively (Supplementary Figure S3d). Oktoberfest therefore merges their results into one rescoring. A candidate reported by both engines is kept once. All candidates are then rescored with prediction-based features only, because engine-specific scores are not comparable between engines (Methods).

In the merged results, 93% of the 57.3 million spectra with a target candidate had two or more target candidates before rescoring. Several candidates per spectrum are therefore typical of such searches, and rescoring has to determine which of them are correct. Particular attention has to be paid to peaks that are shared between candidates. For example, CHIMERYS^26^ distributes the intensity of a shared peak over the peptides that explain it, whereas MSFragger-DDA+^35^ and MSBooster^11^ remove the peaks matched by a higher-ranked candidate before the next candidate is scored. Oktoberfest follows the second approach: it ranks the candidates of a spectrum by how well they match their predicted spectra on the peaks that no other candidate matches, and assigns each shared peak to the highest-ranked candidate that matches it; for all other candidates, this peak counts as not observed (Methods). One *E. coli* spectrum illustrates this (Figure 2b): four of its five candidates were accepted, each with a spectral angle of 0.88 or higher after peak subtraction, and the fifth, a decoy, matched almost no peaks.

**Figure 2:**
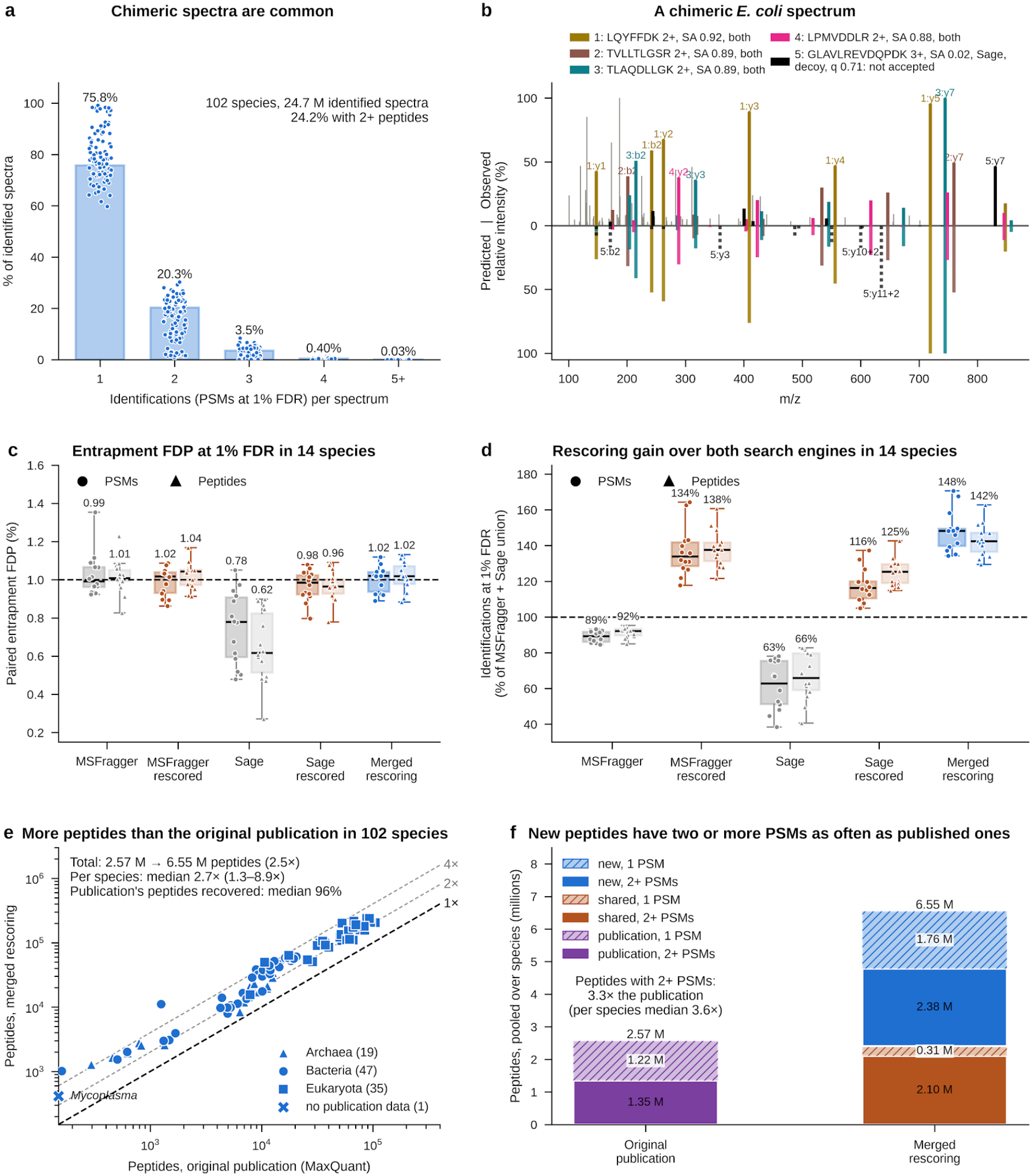
Rescoring All Candidates of Chimeric Spectra from Two Search Engines Increases Identifications at Controlled FDR. (a) Identifications per spectrum at 1% FDR in the merged rescoring of MSFragger and Sage results; bars, all 102 species pooled; points, single species. (b) Mirror plot of one *E. coli* spectrum with five candidates: observed peaks (top) and predicted intensities (bottom), colored by the candidate that explains them. SA, spectral angle after peak subtraction. Labels give the search engine that reported each candidate (MSFragger, Sage or both). (c) Paired entrapment false discovery proportion (FDP) at 1% FDR for 14 species, for each search engine alone, each rescored alone, and the merged rescoring. Dashed line, 1%. (d) Identifications at 1% FDR in the same runs, as a percentage of the union of the two search engines’ own results. In c and d, circles are PSMs and triangles peptides; boxes show quartiles, numbers the median. (e) Peptides per species in the merged rescoring against the original publication for all 102 species; totals and ratios are computed over the 101 species with usable publication data (cross, *Mycoplasma*, without usable publication data). Dashed lines, equal numbers (1×) and two and four times the published number. (f) Peptides pooled over species, by whether they were in the original publication and by the number of supporting PSMs.

Assigning a shared peak to one peptide is a simplification, because several peptides may contribute to it. We therefore assessed how often this occurs among the peptides identified in the same spectrum (Supplementary Figure S4). On average, 0.6 peaks per PSM (5.7% of its matched peaks) were shared with another PSM of the same spectrum. For the PSMs that lost a peak in the subtraction, the spectral angle did not decrease but increased by a median of 0.05.

After rescoring all candidates, 24.7 million spectra were identified at 1% FDR. Of these, 24.2% yielded two or more peptides: two in 20.3% of all identified spectra, three in 3.5% and four or more in 0.4% (Figure 2a). To test whether the FDR is still controlled when each spectrum contributes several peptide identifications, we built peptide-level entrapment databases for 14 of the 102 species (Methods). The entrapment search space was restricted to semi-tryptic peptides, because a non-specific search of the doubled databases was not feasible. In these databases, every target peptide has a shuffled twin, and the FDP is estimated from the accepted twins with the paired estimator^39^. At a reported FDR of 1%, the paired FDP estimate of the merged rescoring ranged from 0.89% to 1.12% at PSM level and from 0.88% to 1.13% at peptide level, with a median FDP of 1.02% at both levels (Figure 2c). Rescoring each search engine alone gave median FDPs of 1.02% (MSFragger) and 0.98% (Sage) at PSM level, and MSFragger with Percolator before rescoring 0.99%. In contrast, Sage’s own q-values were conservative, with a median FDP of 0.78% at PSM level.

A single entrapment database gives one estimate of the FDP, which depends on the randomly generated twin sequences. To measure this variation, we built six entrapment databases each for five species and searched the same spectra with Sage against each of them, using Sage’s FDR estimates. The spectra, the target sequences and the search settings were identical, and only the entrapment sequences and their decoys changed. Within a species, the range of the PSM-level FDP over the six databases (highest minus lowest value) averaged 0.33 percentage points and was 0.45 points for *A. muciniphila* (0.81% to 1.26%; Supplementary Figure S3a). After rescoring these results with Oktoberfest, the range averaged 0.24 percentage points and was 0.22 points for *A. muciniphila* (0.87% to 1.09%; Supplementary Figure S3b). The FDP estimates of the merged rescoring at PSM level, 0.89% to 1.12% across the 14 species, lie within this variation. An FDP estimate from a single entrapment database should therefore be interpreted in light of its expected variation between replicates.

Having confidence in the correctness of the FDR estimate, we assessed the gain in identifications. Relative to the union of the PSMs that MSFragger with Percolator and Sage identified at 1% FDR without prediction-based rescoring, the merged rescoring identified 34% to 71% more PSMs (median 48%) and 29% to 63% more peptides (median 42%) across the 14 species (Figure 2d, where the union corresponds to 100%). The merged rescoring also identified more PSMs than rescoring either engine alone in every species, with a median of 9% more than rescored MSFragger results and 25% more than rescored Sage results.

We then compared our results with those of the original publication by Müller et al.^32^. For the 101 species with published results (Methods), the merged rescoring identified 6.55 million peptides, whereas the original publication reported 2.57 million. This corresponds to a per-species median of 2.7 times as many peptides (Figure 2e), and a median of 96% of the published peptides was recovered. The new peptides were as well supported as the published ones. Of the 4.14 million new peptides, 42.5% were identified by a single PSM, compared with 47.5% of the peptides of the original publication (Figure 2f). In total, the merged rescoring contained 3.3 times as many peptides with two or more PSMs as the original publication. Of the new peptides, 63% lie outside the tryptic search space of the original publication: 58.8% were semi-tryptic and 4.1% non-tryptic, whereas all peptides shared with the original publication were fully tryptic (Supplementary Figure S3f). The gain can therefore not be attributed to rescoring alone. The original publication used MaxQuant with a tryptic search at 1% PSM and protein FDR, and the difference combines the non-specific search space, chimeric identification, the use of two search engines and rescoring. Chimericity, search engine complementarity and peptide support across the 102 species are described further in the Supplementary Notes (Supplementary Figure S3c–f). Taken together, rescoring candidates of chimeric spectra from two search engines added identifications in every species tested, while the entrapment FDP stayed close to 1%.

### 3.3 Competing Site Candidates Localize Phosphosites at a Controlled FLR

For unmodified peptides, rescoring only has to decide whether a PSM is correct. For modified peptides, the site reported by the search engine also has to be correct, and assigning it is most difficult when several S, T or Y residues lie next to each other. Oktoberfest therefore does not rely on the reported site. It predicts the spectrum of every possible site assignment of a phosphopeptide PSM, rescores the PSM with its best-scoring assignment, and attaches an FLR estimate to each call (Figure 3a). To evaluate how many sites are localized and whether the FLR estimate holds, we used three sets of synthetic phosphopeptides with known sites (Methods).

**Figure 3:**
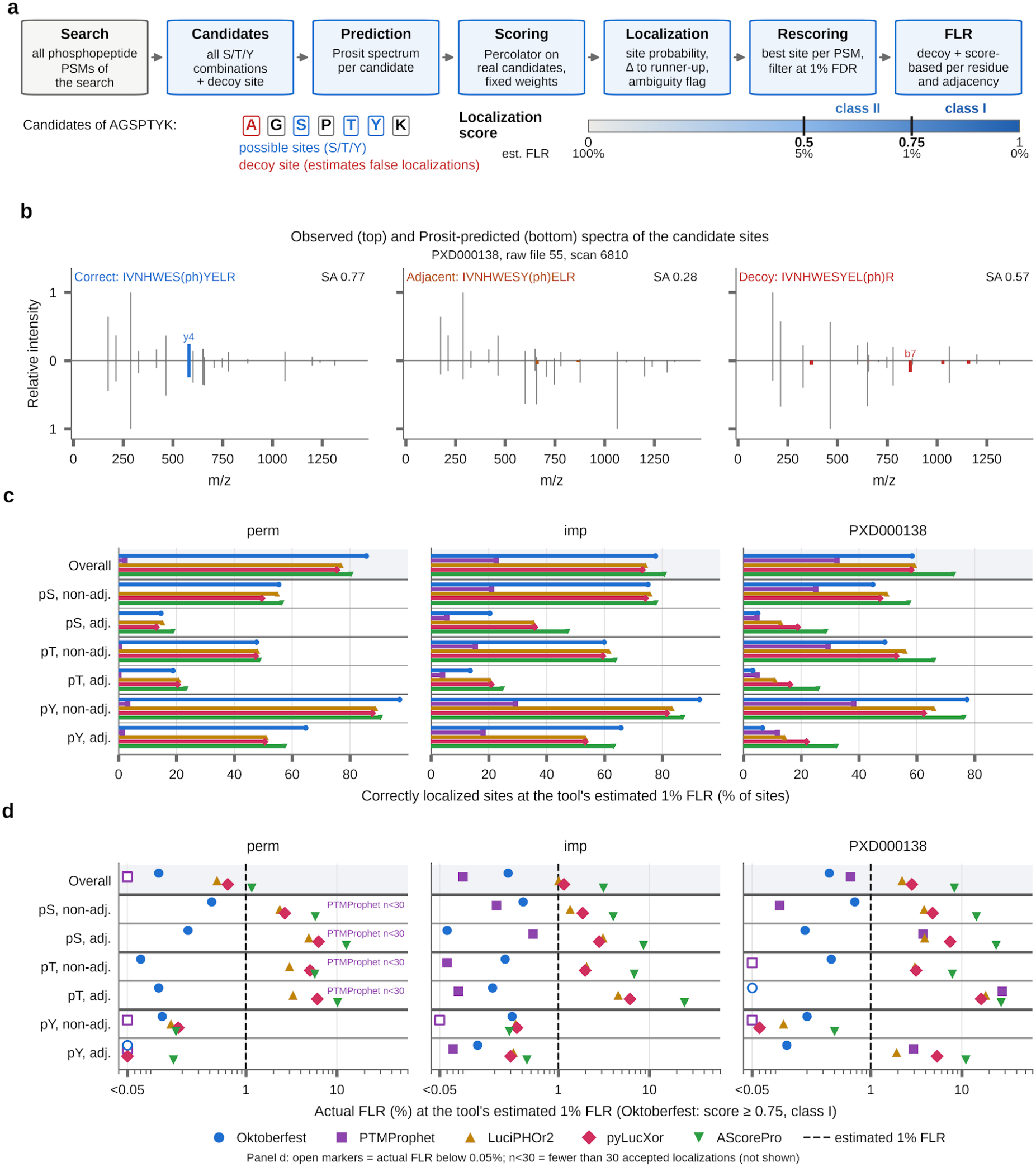
Predicted Spectra Enable Phosphosite Localization with a Reliable False Localization Rate. (a) Workflow: all S/T/Y combinations of a PSM plus decoy sites on one residue type per peptide (A, else G, L or V) are predicted with Prosit and scored with Percolator; the PSM is rescored with its best-scoring site candidate, and the localization score sets the estimated false localization rate (FLR; class I, score ≥ 0.75, 1% FLR). (b) Observed (top) and Prosit-predicted (bottom) spectra of three site candidates of one PSM; the ions that determine each candidate’s site are colored, all other ions gray. SA, spectral angle. (c) Correctly localized sites and (d) actual FLR at each tool’s own estimated 1% FLR, overall and per called residue, split by whether another S/T/Y is adjacent (±1). In c, 100% is the sites any tool localizes in that group; in d, open symbols mark values below 0.05%, and groups with fewer than 30 accepted localizations are not shown (n<30). perm and imp, ProteomeTools sets of synthetic phosphopeptides (Methods); PXD000138, synthetic phosphopeptides^42^, without the 2,397 spectra whose own fragment ions contradict the label (Methods).

For each phosphopeptide PSM reported by the search engine, Oktoberfest enumerates all placements of the phosphate groups on S, T and Y and predicts a spectrum for each with the PTM-aware Prosit models. The site candidates of a PSM then compete in Percolator, and the PSM is rescored with its best-scoring site candidate before the 1% FDR filter is applied. Because candidates that differ only in the site share most fragments, the scoring adds features restricted to the ions that distinguish a candidate from its best-scoring competitor (Figure 3b). To estimate the FLR, each peptide also receives decoy candidates with the phosphate on a residue that cannot carry it. Decoys alone underestimate errors between adjacent sites, and the reported FLR therefore combines the decoy estimate with a score-based estimate, which gives each call an error probability from how closely the competing sites of its spectrum score (Methods). The result is a localization score in which 0.75, the widely used class I threshold^57^, corresponds to an estimated FLR of 1%, and 0.5 to an estimated FLR of 5%.

Compared with rescoring only the site reported by the search engine, rescoring with the best-scoring site assignment changed the number of phosphopeptide PSMs at 1% FDR by less than 1% in all three data sets. We compared Oktoberfest with PTMProphet^31^, LuciPHOr2^28^, pyLucXor^29^ and AScorePro^30^ on these data sets. LuciPHOr2, pyLucXor and AScorePro relocalized the same rescored PSMs as Oktoberfest, whereas PTMProphet was evaluated on the PSMs of its own FragPipe workflow, so that its comparison also includes differences in identification. We split all results by whether another S, T or Y lies directly next to the called site, because localization is most difficult there and the split does not require knowledge of the true sites. When each tool’s ranking was cut at an actual FLR of 1%, Oktoberfest localized the most sites in all six residue-adjacency groups (pS, pT and pY, each split into adjacent and non-adjacent sites) across all three data sets (precision along each ranking in Supplementary Figure S5; sites at an actual 1% FLR in Supplementary Figure S6). For non-adjacent sites, Oktoberfest localized 7% and 9% more sites than the next-best tool on the two ProteomeTools sets and 27% more on PXD000138. For adjacent sites, the corresponding counts were 46,234 versus 30,017 on the perm set and 125,937 versus 96,283 on the imp set. On the adjacent sites of PXD000138, the most challenging group, Oktoberfest localized 3,209 sites, whereas no other tool localized more than 537. These numbers exclude 2,397 spectra of PXD000138 whose own fragment ions contradict their label (Methods). With all spectra, Oktoberfest localized 299 adjacent sites at an actual 1% FLR and LuciPHOr2 537 (Supplementary Table S2).

In practice the true sites are unknown, and users rely on each tool’s own FLR estimate to set a threshold. We therefore determined the actual FLR at each tool’s estimated 1% FLR for each called residue, separately for adjacent and non-adjacent sites (Figure 3c,d). Oktoberfest’s actual FLR stayed below 1% in all 18 groups of the three data sets, with a maximum of 0.67%; at an estimated 5% FLR it was between 0.29% and 2.3% (calibration in Supplementary Figure S7). The constants of the FLR model were selected on PXD000138 (Methods); the perm and imp sets are therefore the independent test. LuciPHOr2, pyLucXor and AScorePro exceeded 1% for pS and pT in every data set, with actual rates of 1.4% to 14.4% for non-adjacent and 2.8% to 27.0% for adjacent sites. For pY, the same tools stayed below 0.5%, except for adjacent pY on PXD000138 (1.9% to 11.1%). PTMProphet stayed below 1% in all groups of the perm and imp sets but accepted far fewer sites there (3,304 and 95,466, compared with 125,440 and 328,315 for Oktoberfest), and exceeded 1% in the three adjacent groups of PXD000138 (3.0% to 28.0%). The original publications of these tools did not report the FLR per residue^27,30,31^. A global estimate can hold on average while it fails for a subgroup: on the perm set, where most sites are phosphotyrosine, the actual FLR of LuciPHOr2 at its estimated 1% was 0.48% over all sites, but 2.4% to 4.9% for pS and pT.

These comparisons rest on synthetic peptides, whose composition differs from biological samples: phosphotyrosine accounts for 89%, 60% and 52% of the evaluated sites in the perm, imp and PXD000138 sets, but for only about 2% of the sites identified in human cells^57^. The results for pY, including the error control that other tools show there, may therefore not apply to experimental data. Within this limit, Oktoberfest localized the most sites at an actual FLR of 1% on all three sets, and at its own estimated 1% FLR the actual rate stayed below 1% in every group.

### 3.4 Data-Guided Label-Free Quantification Without Manual Tuning

Most studies require quantities in addition to identifications and localized sites, and Oktoberfest users previously had to transfer its output to a separate tool for this step. Oktoberfest now quantifies the rescored PSMs, with precursors quantified on MS1 by FlashLFQ^44^, peptides by summing their charge states, and protein groups by picked-group FDR^46^ and directLFQ^47^. For the protein-level steps, the default settings of both tools were used; as these were evaluated in the original publications^46,47^, they were not benchmarked again here. Several settings of precursor quantification depend on the instrument: the MS1 mass tolerance, the retention time window for MBR, the mass error filter for peak apexes and the bin width of the intensity drift correction. Oktoberfest estimates them from the data of each experiment, which we refer to as data-guided quantification (Methods; Supplementary Table S3).

We evaluated precursor quantification on the two ProteoBench DDA modules^43^, a Q Exactive and an Orbitrap Astral data set of human, yeast and *E. coli* digests mixed at known ratios. The Oktoberfest results were scored locally with the code of the modules and are not public submissions (Methods). Without MBR, Oktoberfest quantified 59,551 precursors in at least three runs on the Q Exactive, at a species-weighted median absolute log2 ratio error of 0.185 (Figure 4a; with MBR in Figure 4b). No public submission to this module reached a lower error. The best public submission reached an error of 0.211 with 49,433 quantified precursors, and every submission with more quantified precursors than Oktoberfest had an error of 0.239 or higher (Figure 4c). On the Astral, Oktoberfest quantified 38,846 precursors at an error of 0.191. Two submissions had lower errors of 0.142 and 0.160 but quantified only 16,363 and 20,283 precursors. Among all submissions with more than 30,000 quantified precursors, Oktoberfest had the lowest error (Figure 4d; global error in Supplementary Figure S8a,b).

**Figure 4:**
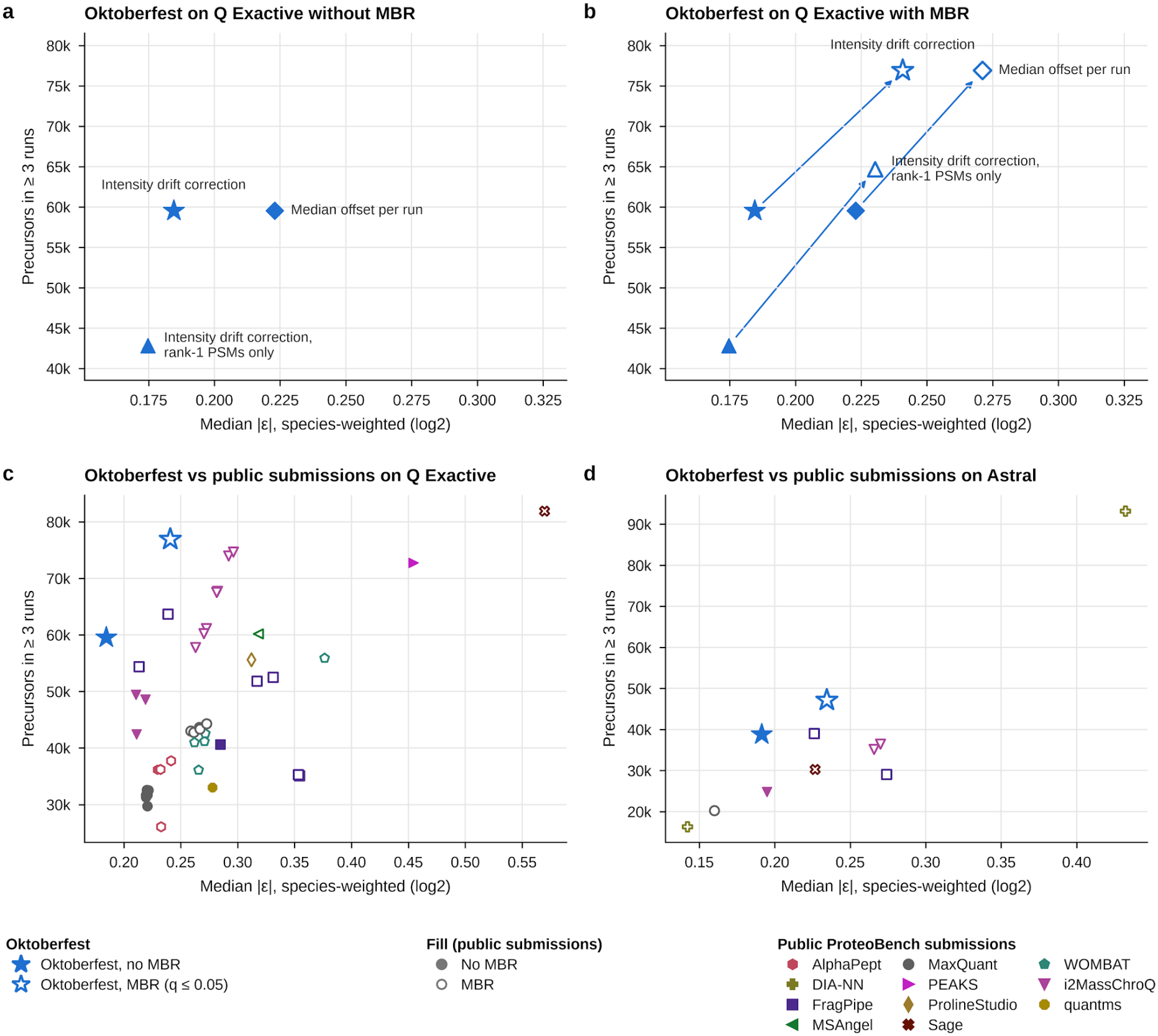
Data-Guided Label-Free Quantification with Oktoberfest on the ProteoBench DDA Precursor Modules. Each point is one result: precursors quantified in at least three runs against the species-weighted median absolute log2 ratio error. (a) Q Exactive without match-between-runs (MBR): intensity drift correction, a median offset per run, and intensity drift correction with rank-1 PSMs only. (b) The same variants with MBR at q ≤ 0.05; filled symbols repeat the positions from panel a, and arrows lead to the same variant with MBR. (c) Q Exactive and (d) Orbitrap Astral: Oktoberfest with intensity drift correction, without and with MBR, among all public ProteoBench submissions (July 2026). Filled symbols, no MBR; open symbols, MBR. Oktoberfest results were scored locally with ProteoBench 0.19.0 and are not public submissions.

To determine how each part of the workflow contributes to this result, we evaluated the parts separately. First, we assessed the contribution of the chimeric identifications described in Section 3.2. With rank-1 PSMs only (Methods), the number of quantified precursors decreased to 42,808 on the Q Exactive and 26,783 on the Astral, so that the lower-ranked PSMs of chimeric spectra added 39% and 45% more quantified precursors. The error increased slightly when they were included, from 0.175 to 0.185 on the Q Exactive and from 0.174 to 0.191 on the Astral (Figure 4a; Supplementary Table S3). Consistent with this, precursors that were quantified only because of lower-ranked PSMs were less abundant and had a higher error than precursors identified by rank-1 PSMs, with a species-weighted error of 0.271 compared with 0.169 on the Q Exactive and 0.276 compared with 0.174 on the Astral (Methods; Supplementary Figure S9).

Next, we assessed the intensity drift correction. Precursor intensities drift over the gradient, and the drift differs between runs, so that a single offset per run cannot correct it. Oktoberfest therefore fits one drift curve per run from the precursors that vary least across runs and divides the intensities by this curve (Methods). Compared with a median offset per run on the same peaks, this correction lowered the species-weighted error from 0.223 to 0.185 on the Q Exactive and from 0.199 to 0.191 on the Astral (Figure 4a; Supplementary Table S3). Because the reference precursors are chosen without knowledge of the sample groups, no experimental design has to be provided for this correction.

We then examined MBR, which is optional and controlled by a q-value threshold. Accepting transferred identifications at q ≤ 0.05 increased the number of quantified precursors by 29% to 76,924 on the Q Exactive and by 21% to 47,156 on the Astral, at the cost of higher errors of 0.241 and 0.234, respectively (Figure 4b). Precursors quantified only with MBR had the lowest intensities and a species-weighted error of 0.558 and 0.618 (Supplementary Figure S9). Most of the additional error originated from *E. coli*, the species with the largest expected ratio; on the Q Exactive, its median error increased from 0.268 to 0.400. Nevertheless, only one public submission on each module reported more quantified precursors than Oktoberfest with MBR, and both had errors above 0.4.

Finally, the settings estimated from the data differed between the two instruments: an MS1 tolerance of ±5.19 ppm and an MBR window of 0.88 min on the Q Exactive, and ±3.42 ppm and 0.039 min on the Astral (Supplementary Table S3). To test these estimates, we repeated the quantification with FlashLFQ’s default tolerance (10 ppm) and MBR window (1.5 min) and a fixed bin width of 0.5 min. The error was higher with the fixed settings in all four comparisons: 0.194 and 0.201 compared with 0.185 and 0.191 without MBR, and 0.251 and 0.262 compared with 0.239 and 0.233 in a repeated run with MBR, while the number of quantified precursors differed by less than 3% (Supplementary Figure S8c,d). Users can therefore analyze data from either instrument without choosing these values themselves. Overall, without MBR, Oktoberfest reached the lowest error among public submissions of similar or greater depth on both instruments, with all four settings estimated from the data.

## 4 Conclusions

Oktoberfest 1.0 extends data-driven rescoring from one PSM per spectrum to all candidates of a spectrum. The peptides co-isolated in a chimeric spectrum, the candidates reported by several search engines and the alternative site assignments of a modified peptide are scored against the same spectrum with predicted fragment intensities, and in relation to each other. The same workflow then quantifies the rescored identifications, so that one tool leads from search results to precursors, peptides, protein groups and localized phosphosites.

Scoring more candidates per spectrum is only useful if the error rates of the results remain controlled. We therefore tested each step against a ground truth. With entrapment databases, the merged rescoring of two search engines identified a median of 48% more PSMs than both engines without prediction-based rescoring, at an FDP close to the nominal 1%. With synthetic phosphopeptides, the FLR estimate held for each residue and for adjacent and non-adjacent sites. On two benchmark data sets with known ratios, the additional identifications increased the number of quantified precursors by 39% and 45% compared with rank-1 PSMs only.

In the data reanalyzed here, 24% of the identified spectra yielded two or more peptides. To analyze proteomes in greater depth and in less time, the field is moving toward wider isolation windows^26,35^ and shorter gradients^58^, and both make co-isolation more frequent. Because Oktoberfest rescores all candidates of a spectrum, it can be applied to such data without changes, and the same approach could be extended to DIA^59^. The number of candidates also grows when more modifications are considered, since each modified peptide has several possible site assignments. The localization procedure presented here only requires a prediction model and decoy sites, and can therefore be applied to the other modifications covered by Prosit-PTM once synthetic reference sets are available to test the FLR estimate. As the number of candidates per spectrum increases in both cases, so does the importance of verifying the error rates. The entrapment test used here could therefore be offered within Oktoberfest, so that users can assess FDR control for their own data and search space. Oktoberfest 1.0 is open source (https://github.com/wilhelm-lab/oktoberfest) and available through a public web server (https://prosit.wilhelmlab.org), which can also be run locally for confidential data.

## Data Availability

Oktoberfest 1.0 is publicly available at https://github.com/wilhelm-lab/oktoberfest and through the web server https://prosit.wilhelmlab.org. Search parameter files, analysis scripts, input files, seeds, and checksums that rebuild the entrapment databases are deposited at Zenodo (https://doi.org/10.5281/zenodo.25013526). Raw data are available from the PRIDE database under the accession codes PXD014877 and PXD028735 for chimeric spectra and label-free quantification, respectively. The Orbitrap Astral files are available through the ProteoBench module. Synthetic phosphopeptides for PTM analysis are available in PRIDE under accession code PXD000138 (96 HCD files) and PXD070496 (Phospho-perm/imp).

## Supporting Information

Supporting figures and tables (PDF): architecture of Oktoberfest (Supplementary Figure S1); architecture and user interface of the web server (Supplementary Figure S2); entrapment variation and identifications across the 102 species (Supplementary Figure S3); shared fragment peaks and peak subtraction (Supplementary Figure S4); precision of phosphosite localization along each tool’s ranking (Supplementary Figure S5); phosphosite localization at an actual 1% FLR (Supplementary Figure S6); calibration of the Oktoberfest false localization rate estimate (Supplementary Figure S7); label-free quantification on the ProteoBench DDA modules with the global median error and with fixed settings (Supplementary Figure S8); quantification error by type of identification (Supplementary Figure S9); entrapment databases of the 14 species (Supplementary Table S1); phosphosite localization on PXD000138 without and with the excluded spectra (Supplementary Table S2); data-guided quantification settings and normalization variants (Supplementary Table S3); supplementary notes on database searches and tool settings, the job submission workflow of the web server, and chimeric spectra and search engine complementarity.

Per-species numbers for the 102 species, including the proteome used (Supplementary Data S1) (XLSX)

Search parameters of MSFragger and Sage for all analyses (Supplementary Data S2) (XLSX)

## Author Contributions

W.G. and M.W. conceived the study. W.G., C.C.S. and V.-G.G. developed the software and W.G., A.S. and O.S. the web server and its interface. W.G. performed the analyses, curated the data and validated the software. W.G. and C.C.S. prepared the figures. W.G., V.-G.G., P.N., O.S. and C.C.S. wrote the original draft, and all authors reviewed and edited the manuscript. M.W. supervised the work and acquired the funding. All authors have given approval to the final version of the manuscript.

## Notes

The authors declare no competing financial interest.

## Acknowledgments

Funded in part by the European Union. Views and opinions expressed are however those of the author(s) only and do not necessarily reflect those of the European Union or the European Research Council Executive Agency. Neither the European Union nor the granting authority can be held responsible for them. This work is partly supported by the (now) German Federal Ministry of Research, Technology and Space (BMFTR) under various funding schemes (ProteomeTools, 031L0008A), the ERC grant (ORIGIN, 101077037), European Union’s Horizon 2020 Program (EPIC-XS, H2020-INFRAIA-2018-1, 823839), Marie Skłodowska-Curie Doctoral Network (ProtAIomics, HORIZON-MSCA-2024-DN-01-01, 101227009), and the Elite Network of Bavaria (F-6-M5613.6.K-NW-2021-411/1/1).

This project is also supported by the Innovative Health Initiative Joint Undertaking (IHI JU) under grant agreement No 101165643. The JU receives support from the European Union’s Horizon Europe research and innovation programme and COCIR, EFPIA, Vaccines Europe, EuropaBio and MedTech Europe and Breakthrough T1D and VeriSIM Life. Funded by the European Union, the private members, and those contributing partners of the IHI JU. Views and opinions expressed are however those of the author(s) only and do not necessarily reflect those of the aforementioned parties. Neither of the aforementioned parties can be held responsible for them.

Claude (Anthropic) was used to turn the authors’ outlines and notes into text, to revise it and to help write the analysis scripts. The authors reviewed all text and code and take responsibility for it.

