## Supplementary for "Serving Rescoring, Localization and Quantification on One Table with Oktoberfest"

[1] Computational Mass Spectrometry, Technical University of Munich, Freising, Bavaria, Germany
[2] Munich Data Science Institute, Technical University of Munich, Garching, Bavaria, Germany
[*] Corresponding author: Mathias Wilhelm (mathias.wilhelm@tum.de)

### Table of Contents

| | |
|---|---|
| **Supplementary Notes** | **3** |
| Database Searches and Tool Settings | 3 |
| Job Submission Workflow of the Oktoberfest Web Server | 4 |
| Chimeric Spectra and Search Engine Complementarity | 5 |
| **Supplementary Figures** | **6** |
| Figure S1 | Architecture of Oktoberfest and Components Added Since 2023 | 6 |
| Figure S2 | Architecture and User Interface of the Oktoberfest Web Server | 7 |
| Figure S3 | Entrapment Variation and Identifications across the 102 Species | 8 |
| Figure S4 | Shared Fragment Peaks and Peak Subtraction in 15 Species | 10 |
| Figure S5 | Precision of Phosphosite Localization along Each Tool's Ranking | 11 |
| Figure S6 | Phosphosite Localization at an Actual 1% FLR | 12 |
| Figure S7 | Calibration of the Oktoberfest False Localization Rate Estimate | 13 |
| Figure S8 | Label-Free Quantification on the ProteoBench DDA Modules with the Global Median Error and with Fixed Settings | 14 |
| Figure S9 | Quantification Error by Type of Identification | 15 |
| **Supplementary Tables** | **16** |
| Table S1 | Entrapment Databases of the 14 Species | 16 |
| Table S2 | Phosphosite Localization on PXD000138 Without and With the Excluded Spectra | 17 |
| Table S3 | Data-Guided Quantification Settings and Normalization Variants | 19 |

### Supplementary Notes

#### Database Searches and Tool Settings

**Split databases.** Sage keeps the full fragment index in memory, so each database was searched in chunks of at most 150 MB of FASTA, with every entry next to its decoy. A PSM found in several chunks was kept once, as a target if any chunk reported it as a target, and the five best PSMs per spectrum by hyperscore were kept and ranked again. Sage trains its discriminant model and estimates its q-values within each chunk. Scores of different chunks are therefore not comparable, and q-values cannot be recomputed over a whole database. MSFragger databases above the capacity of the Java heap (about 2.65 GB of peptide FASTA per 170 GB) were split with FragPipe's *msfragger_pep_split.py*, in a copy patched to write ranked pepXML output for more than one reported candidate. For split entrapment searches, mass calibration ran once before the part searches, on a subset of the entries. For the split 102-species search (*Triticum aestivum*, four parts) mass calibration was off.

**Entrapment databases.** Up to 20 shuffles were tried to find a twin that is neither a target peptide nor another twin; a peptide without such a shuffle has no twin, which affected at most 0.1% of the peptides (ratio of twins to targets 0.9989 to 1.0000). A decoy whose reversed interior equaled a target, a twin, a contaminant, another decoy or its own peptide received a shuffled interior instead (seeded, up to 20 tries, unique in the database); this concerned 0.19 to 0.77% of the decoys of a species (Table S1). Identifications of decoys that still collided with another entry were removed before counting. In the FASTA file each target is followed by its twin and their two decoys, so that a split database keeps them in the same part and they compete as in an unsplit search. The ratio of accepted entrapment identifications to accepted decoys, expected to be about 0.5 with one twin and one decoy per target, served as a check of the database construction.

**Comparison with the original publication.** *Mycoplasma* was excluded from the comparison with the original publication because its original result folder holds the files of another species.

**Baselines.** For the MSFragger baseline, Percolator ran on the pin files of all raw files of a species together, with the options given in the main Methods but no fixed initial direction; the precursor charge that MSFragger appends to the peptide was removed, so that Percolator's peptide level is per sequence. For the Sage baseline, PSMs were accepted by spectrum_q and peptides by the peptide_q of their best PSM, each within its chunk.

**Peak filters.** Peaks were kept if they belonged to an MS2 identification, or to an MBR transfer at or below the q-value threshold where MBR is reported; FlashLFQ's random retention time decoys were never kept. Peaks with zero intensity and peaks shared by several precursors were removed. A peak was also removed if its apex mass error was further from the median of its file than the 90th percentile of the absolute deviations of the MS2-identified peaks of that file (±3.8 to 3.9 ppm on the Q Exactive, ±1.3 ppm on the Astral). One peak per precursor and file was kept, preferring a peak of an MS2 identification and then the most intense one.

**MS1 mass errors.** For the MS1 tolerance of FlashLFQ, the MS1 scan before the MS2 scan of each of 5,000 random identifications was searched within ±10 ppm for the two most abundant isotopes of the peptide, calculated from its elemental composition. The most intense peak of the most abundant isotope whose second isotope was present at the same mass error (within 3 ppm) gave the mass error of the identification.

**Phosphopeptide data sets.** The perm set consists of the pools TUM_perm_pS, pT and pY, 1 to 4, acquired with 3xHCD and 2xIT/2xHCD methods, and the imp set of the pools TUM_mod_imp_pSTY.

**Localization features.** The first Percolator step of the localization uses these features: fractions of observed ions and of observed modified ions, observed intensity, sums of observed and predicted intensity, spectral angle, fractions of ions observed and predicted and of ions observed but not predicted, intensities of modified fragments (absolute and relative to the most intense annotated peak), and the fractions of intensity in the neutral loss and in ions that cannot lose phosphoric acid. Every candidate receives a unique precursor mass, so that Percolator keeps all candidates of a spectrum.

**Localization tools.** LuciPHOr2 (version 2020_04_03) was run with one model per data set and its global FLR; pyLucXor through onsite 0.0.6 with one model per file and its global FLR; AScorePro (MPToolKit, commit d0991bc) with the FLR implied by the AScore p-values (running mean of 10^(−AScore/10) of the least confident site). PTMProphet was run within FragPipe 21.2 on its own PSMs, with the options KEEPOLD STATIC EM=1 NIONS=b after Percolator; results were filtered to 1% PSM and peptide FDR with Philosopher 5.1.0 (filter --sequential), and localizations were taken from the best-localization column. For PXD000138 the mzML files were rewritten with an index (pyOpenMS 3.6.0), which PTMProphet requires.

**Spectra excluded from PXD000138.** In this data set, the phosphorylated residue and its neighbors vary within a library. A peptide with another S, T or Y next to its phosphosite therefore has an isobaric partner in the same library in which the two residues are swapped, and the partner carries its phosphate at the same position. A spectrum of the partner can be identified as the labeled peptide with the phosphate on the neighboring residue. We tested the 12,778 spectra that were reported by any tool and whose labeled peptide has such a neighbor, using only the observed peaks and theoretical fragment masses and no prediction, score or localization call. A spectrum was excluded if two conditions were met. First, the share of the phosphoric acid neutral loss (−98 Da) on b and y fragments covering both positions fitted the partner's residue at the phosphorylated position (above 0.5 for pS and pT, below 0.3 for pY). Second, none of the fragment ions specific to the labeled form (more than 40 ppm from every ion of the three alternative forms) was observed within 20 ppm. Peaks of the precursor, its isotopes and its neutral losses were removed first; methionine oxidation and N-terminal acetylation were set from the precursor mass. Both conditions were met by 2,397 spectra, which were removed for all tools; in 360 of them, fragment ions specific to the partner were observed. Table S2 lists the results without and with these spectra. With all spectra, Oktoberfest localized 299 adjacent sites at an actual 1% FLR and LuciPHOr2 537, and the actual FLR of Oktoberfest at an estimated 1% was 1.87% for adjacent sites.

##### Job Submission Workflow of the Oktoberfest Web Server

The web server takes a user through a job in three steps. The user first selects the job type (Figure S2b). The configuration builder then collects the input files and options for that job, shown here for rescoring MSFragger results with two mzML files, and previews the resulting

Oktoberfest configuration before submission (Figure S2c). Once submitted, the job is queued, its status is shown, and the result files can be downloaded when it has finished (Figure S2d).

##### Chimeric Spectra and Search Engine Complementarity

Chimeric spectra were more frequent in species with more identifications: the share of identified spectra with two or more peptides rose with the number of identified spectra per species (Spearman $\rho = 0.66$, $p = 8 \times 10^{-14}$), to about 40% in species with one raw file (Figure S3c). Across all 102 species, searched without enzyme specificity, MSFragger identified a median of 90% of the PSMs in the union of the two engines’ own results, Sage 65% and the merged rescoring 149% (peptides: 92%, 67% and 141%; Figure S3d). Pooled over species, 47.5% of the peptides of the original publication were identified by a single PSM, compared with 12.7% of the shared and 42.5% of the new peptides of the merged rescoring (Figure S3e shows the share per species). All shared peptides were fully tryptic, whereas most new peptides were not: pooled over species, 37.2% of the new peptides were fully tryptic, 58.8% semi-tryptic and 4.1% non-tryptic (Figure S3f). Over all peptides of the merged rescoring, 60.3% were fully tryptic, 37.2% semi-tryptic and 2.6% non-tryptic, and 1.4% of the PSMs were non-tryptic.

Before rescoring, 58.2 million spectra had at least one candidate scored by Percolator. Of the 57.3 million spectra with a target candidate, 93.4% had two or more target candidates (58% to 97% per species). After rescoring, 24.7 million spectra were identified at 1% FDR. Shared fragment peaks were measured among the peptides identified in the same spectrum for 15 species with one raw file (Methods). On average, 5.7% of the matched peaks were shared (4.5% to 7.5%), 51% of the PSMs had at least one shared peak (35% to 57%), and 26% lost at least one peak in the subtraction (17% to 31%), which removed 2.9% of the matched peaks (2.3% to 3.9%). The share of shared peaks was only weakly correlated with the share of chimeric spectra (Spearman $\rho = 0.33$), whereas the share of PSMs with a shared peak ($\rho = 0.56$) and the gain in spectral angle of PSMs that lost a peak ($\rho = 0.85$; median 0.05) increased with it (Figure S4).

### Supplementary Figures

#### Figure S1 | Architecture of Oktoberfest and Components Added Since 2023

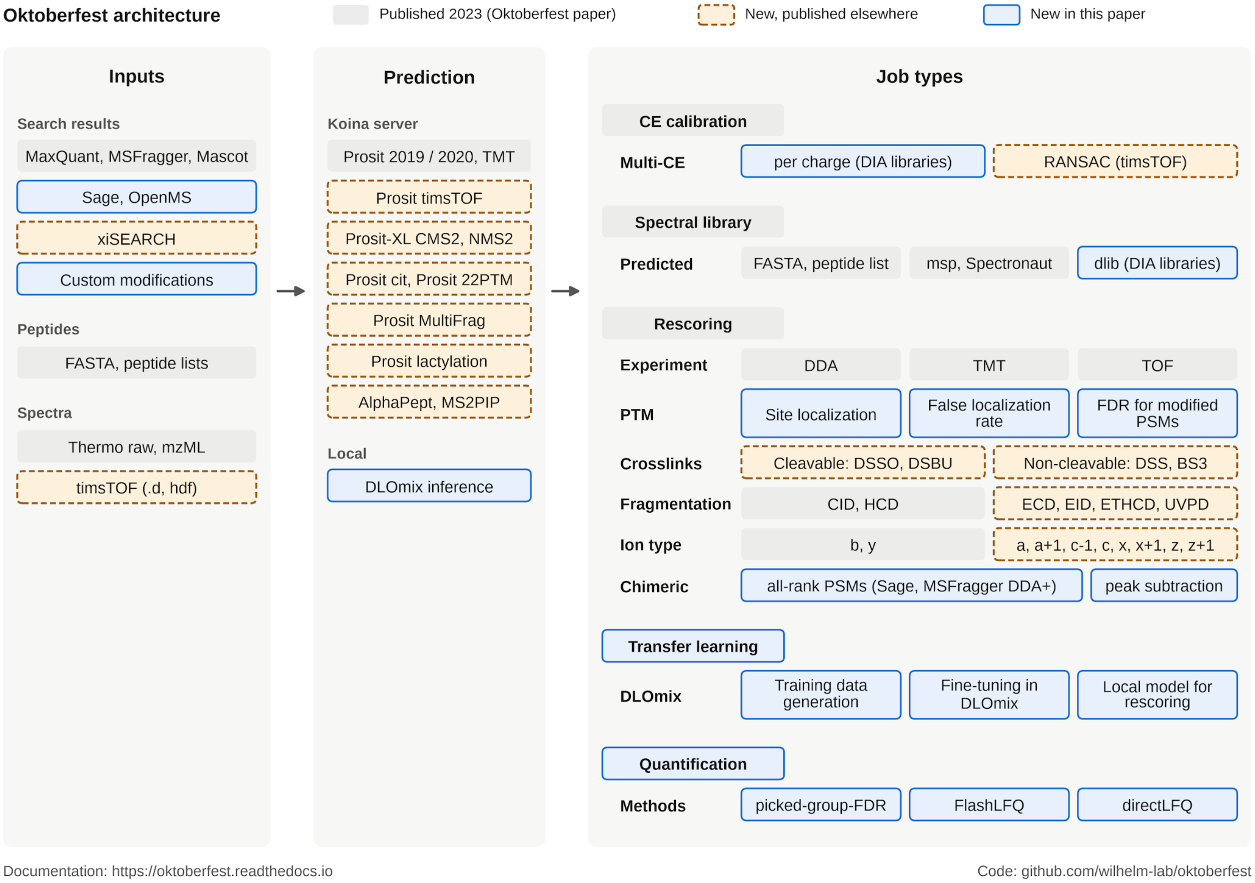

Inputs (search engine results, peptide lists or FASTA files for in silico libraries, and spectra) are annotated and passed to fragment intensity and retention time prediction, either through a Koina server or with local DLOmix inference. The predictions feed collision energy (CE) calibration, spectral library generation, rescoring with optional quantification, and transfer learning, a workflow in which Oktoberfest generates the training data for DLOmix and rescores with the fine-tuned model. Gray, published in 2023; amber with dashed outline, added since and published elsewhere; blue, new in this work.

### Figure S2 | Architecture and User Interface of the Oktoberfest Web Server

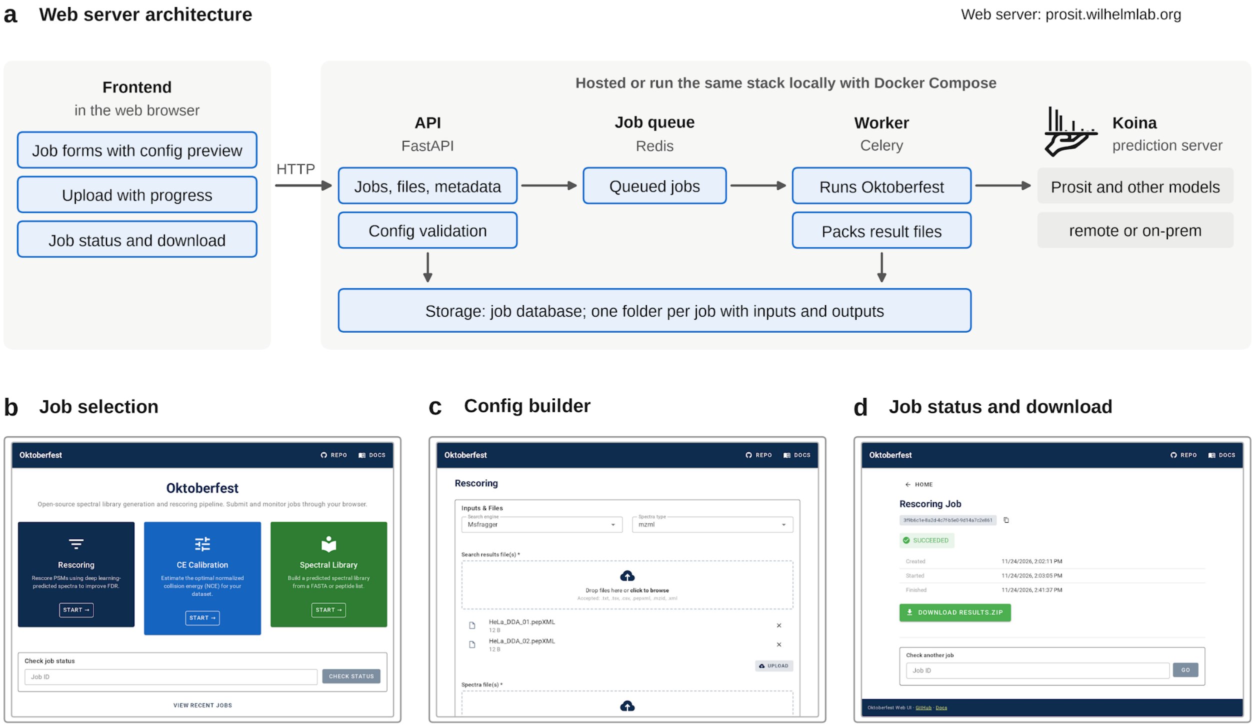

(a) Architecture: a browser frontend with job forms, configuration preview, upload and job status; an API (FastAPI) that stores jobs, files and metadata and validates configurations; a job queue (Redis); and a worker (Celery) that runs Oktoberfest, requests predictions from a Koina server and packs the result files. Each job has one folder with its inputs and outputs. The public server runs at prosit.wilhelmlab.org, and the same stack can be run locally with Docker Compose against a remote or on-premises Koina instance. (b) Job selection. (c) Configuration builder, shown for a rescoring job with MSFragger results and two mzML files. (d) Job status and result download. The screenshots use placeholder inputs.

### Figure S3 | Entrapment Variation and Identifications across the 102 Species

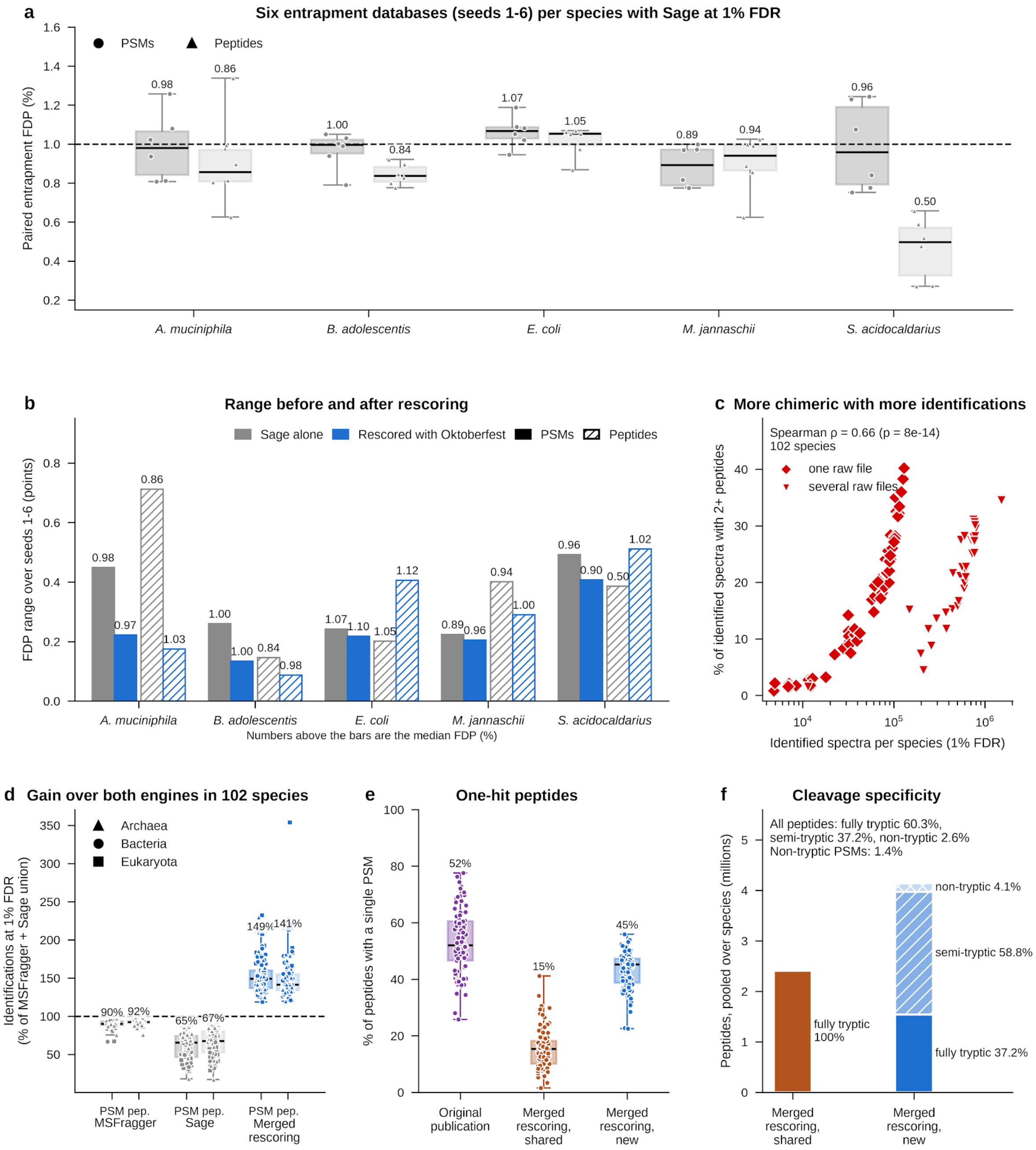

(a) Paired entrapment FDP at 1% FDR of Sage's own q-values for five species over six entrapment databases with independently shuffled twins (seeds 1 to 6). Circles, PSMs; triangles, peptides; boxes show quartiles, numbers the median; dashed line, 1%. (b) Range of the paired entrapment FDP over the six databases (highest minus lowest value, in percentage points) for Sage's own q-values and after rescoring with Oktoberfest. Filled bars, PSMs; hatched bars, peptides; numbers, median FDP in %. (c) Share of identified spectra with two or more peptides against the number of identified spectra per species at 1% FDR in the merged rescoring (102 species; Spearman $\rho = 0.66$, $p = 8 \times 10^{-14}$). Diamonds, species with one raw file; triangles, species with several raw files. (d) PSMs and peptides identified at 1% FDR by MSFragger, by Sage and by the merged rescoring, as a percentage of the union of the two engines' own results, for the 102 species searched without enzyme specificity. Symbols mark Archaea, Bacteria and Eukaryota; numbers, medians. (e) Share of peptides supported by a single PSM in the original publication and among the peptides of the merged rescoring that are shared with or new relative to the publication. (f) Peptides pooled over species by cleavage specificity, for peptides of the merged rescoring shared with the original publication and for new peptides.

### Figure S4 | Shared Fragment Peaks and Peak Subtraction in 15 Species

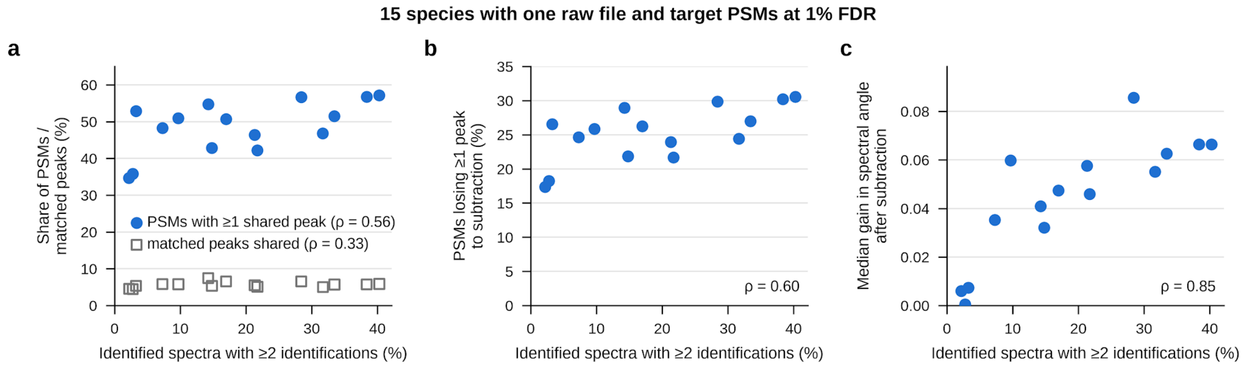

One point per species with one raw file; x axis, share of identified spectra with two or more identifications. Only target PSMs at 1% FDR in spectra with two or more of them were annotated again, and only observed peaks were counted. (a) Share of PSMs with at least one peak shared with another PSM of the spectrum (circles) and share of matched peaks that are shared (squares). (b) Share of PSMs that lost at least one peak in the peak subtraction. (c) Median gain in spectral angle after peak subtraction for the PSMs that lost a peak. $\rho$, Spearman correlation.

### Figure S5 | Precision of Phosphosite Localization along Each Tool's Ranking

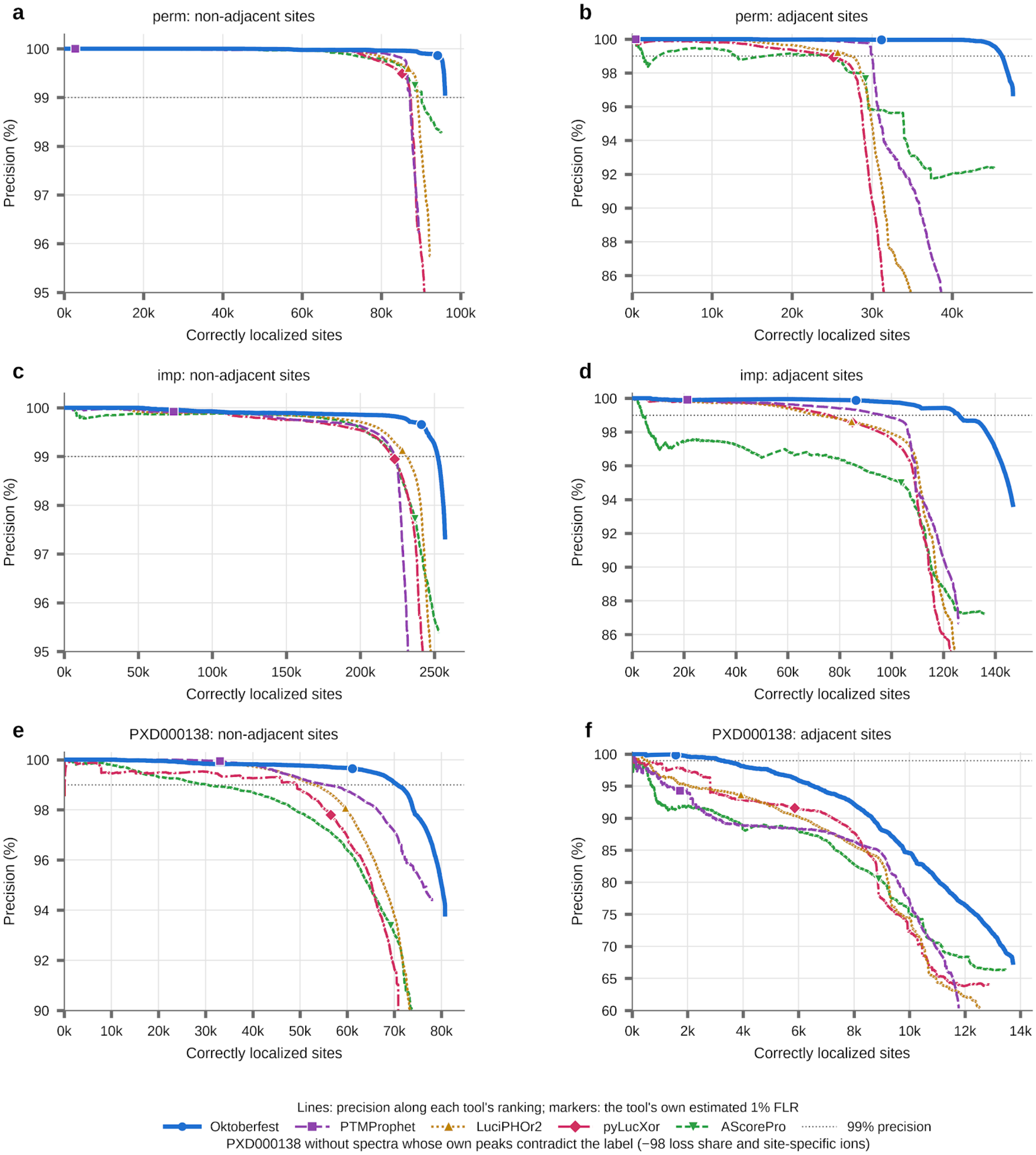

Precision against the number of correctly localized sites for Oktoberfest, PTMProphet, LuciPHOr2, pyLucXor and AScorePro on (a, b) the perm set, (c, d) the imp set and (e, f) PXD000138, for sites without (a, c, e) and with (b, d, f) an adjacent S, T or Y. Lines follow each tool's own ranking; markers show each tool's estimated 1% FLR; the dotted line marks 99% precision. Precision axes differ between panels. For PXD000138, the 2,397 spectra whose own fragment ions contradict the label were excluded (Supplementary Notes).

### Figure S6 | Phosphosite Localization at an Actual 1% FLR

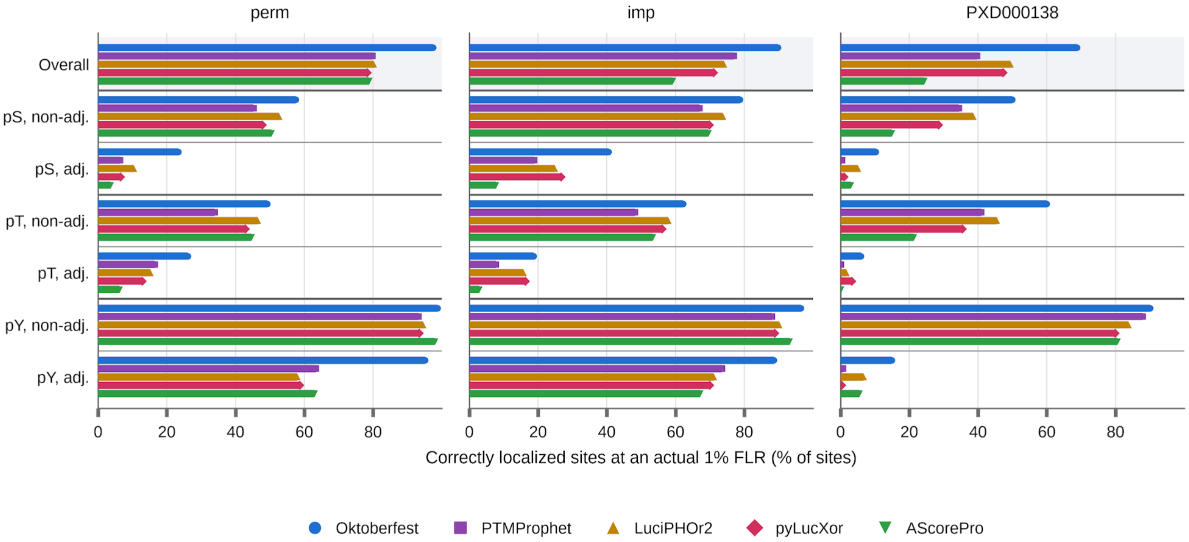

Correctly localized sites, as a percentage of the sites that any tool localizes in the group, when each tool's ranking is cut where its actual FLR against the known sites reaches 1%. Results are shown for the perm, imp and PXD000138 sets, overall and per called residue (pS, pT, pY), split by whether another S, T or Y is adjacent (adj.) or not (non-adj.). The cut is made separately within each group. PXD000138 is shown without the 2,397 spectra whose own fragment ions contradict the label (Supplementary Notes).

### Figure S7 | Calibration of the Oktoberfest False Localization Rate Estimate

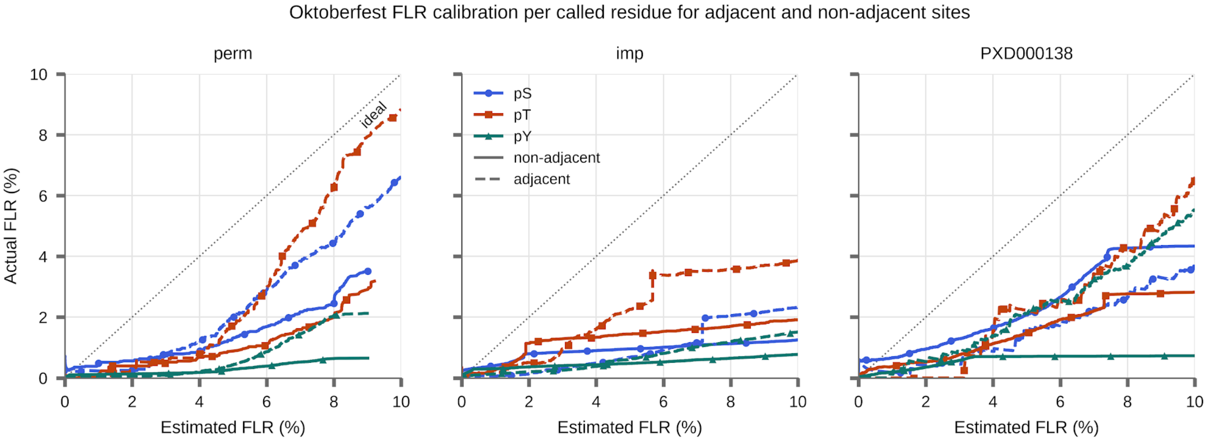

Actual against estimated FLR of Oktoberfest per called residue (pS, circles; pT, squares; pY, triangles) for sites without (solid lines) and with (dashed lines) an adjacent S, T or Y, on the perm, imp and PXD000138 sets. The dotted diagonal marks equal actual and estimated FLR; curves below it indicate a conservative estimate. PXD000138 is shown without the 2,397 spectra whose own fragment ions contradict the label (Supplementary Notes).

### Figure S8 | Label-Free Quantification on the ProteoBench DDA Modules with the Global Median Error and with Fixed Settings

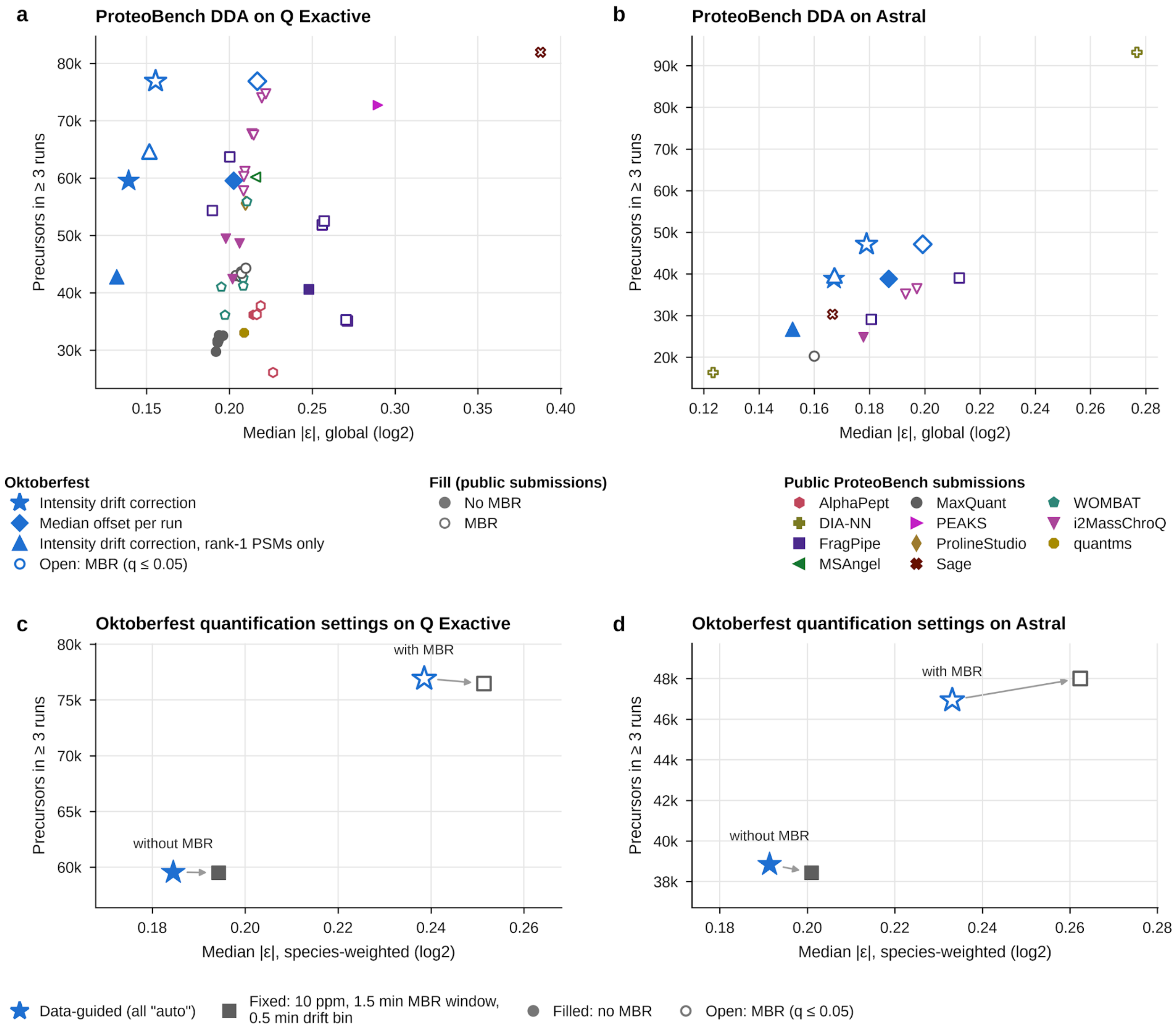

Precursors quantified in at least three runs against the global median absolute log2 ratio error $|\varepsilon|$ for (a) the Q Exactive and (b) the Orbitrap Astral module. Oktoberfest results: intensity drift correction (stars), one median offset per run (diamonds) and intensity drift correction with rank-1 PSMs only (triangles); filled symbols, no match-between-runs (MBR); open symbols, MBR at $q \leq 0.05$. Other symbols are public ProteoBench submissions (July 2026), shaped and colored by software. (c) Q Exactive and (d) Orbitrap Astral: precursors quantified in at least three runs against the species-weighted median absolute log2 ratio error, with settings estimated from the data and with fixed settings (MS1 tolerance of 10 ppm, MBR window of 1.5 min, bin width of the intensity drift correction of 0.5 min; apex mass error filter as in the data-guided run). Filled symbols, no MBR; open symbols, MBR at $q \leq 0.05$; arrows point from the data-guided to the fixed settings. All results were scored with ProteoBench 0.19.0.

### Figure S9 | Quantification Error by Type of Identification

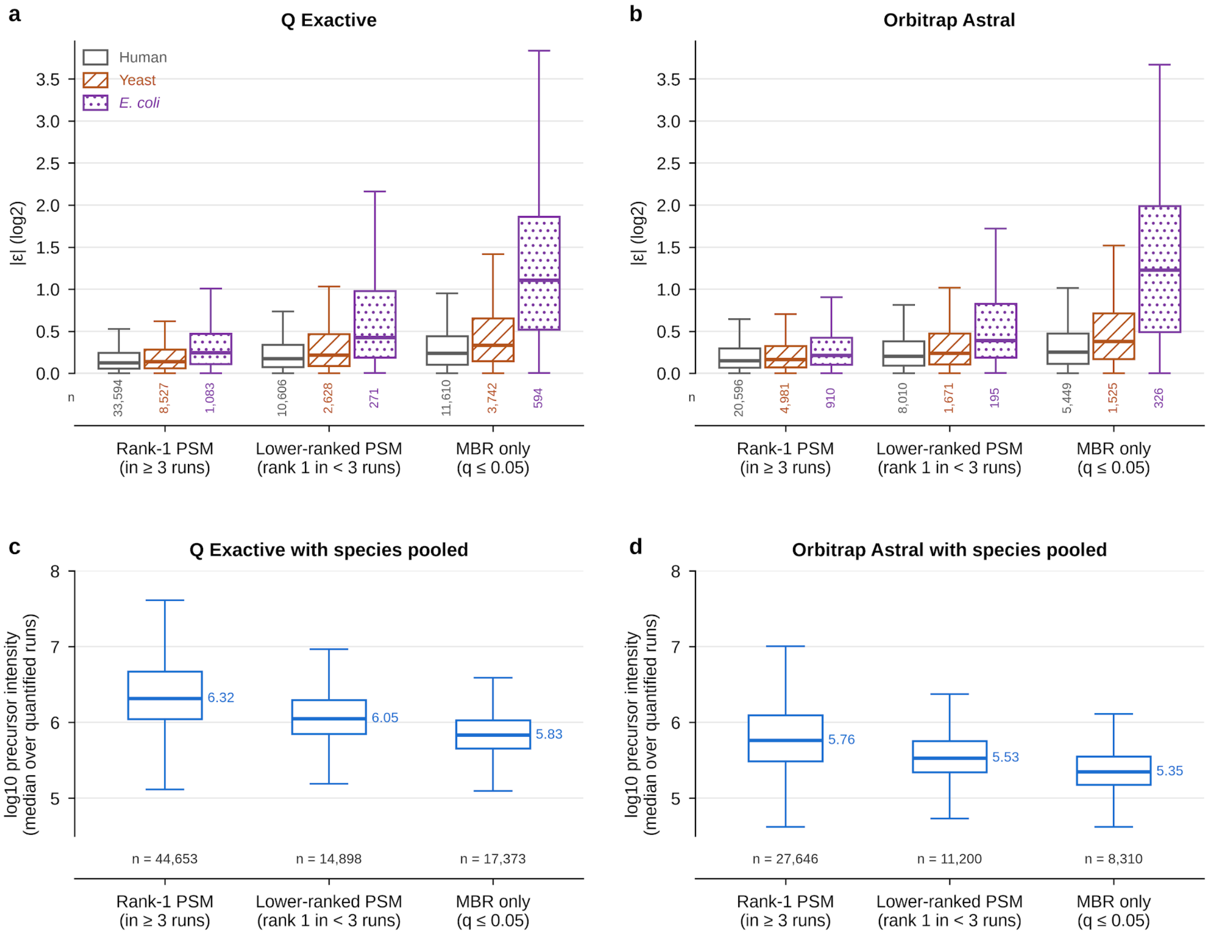

Absolute log2 ratio error of precursors quantified in at least three runs on (a) the Q Exactive and (b) the Orbitrap Astral module, by species and by type of identification (Methods): identified by rank-1 PSMs in at least three runs, quantified only because of lower-ranked PSMs of chimeric spectra, or quantified only with match-between-runs (MBR) at $q \leq 0.05$. Boxes show quartiles, whiskers 1.5 times the interquartile range; numbers, precursors per box. (c, d) Median precursor intensity for the same three types, species pooled.

### Supplementary Tables

#### Table S1 | Entrapment Databases of the 14 Species

Peptide-level entrapment databases built from semi-tryptic peptides of each proteome (twins generated with seed 2, used for Figure 2c and 2d).

| Species | Target peptides | Entrapment twins | Twin ratio | Contaminant entries | Decoys | Entries incl. decoys | Decoys replaced by a shuffle | % of decoys |
|---|---|---|---|---|---|---|---|---|
| Akkermansia muciniphila | 2,447,332 | 2,447,304 | 0.999989 | 111,006 | 5,005,642 | 10,011,284 | 10,874 | 0.22 |
| Arabidopsis thaliana | 34,381,054 | 34,375,821 | 0.999848 | 110,350 | 68,867,225 | 137,734,450 | 411,917 | 0.60 |
| Bacteroides fragilis | 5,042,291 | 5,042,202 | 0.999982 | 110,978 | 10,195,471 | 20,390,942 | 26,317 | 0.26 |
| Bifidobacterium adolescentis | 1,849,660 | 1,849,634 | 0.999986 | 111,028 | 3,810,322 | 7,620,644 | 7,403 | 0.19 |
| Caenorhabditis elegans | 24,991,542 | 24,989,085 | 0.999902 | 109,940 | 50,090,567 | 100,181,134 | 255,725 | 0.51 |
| Clostridium bolteae | 6,288,715 | 6,288,646 | 0.999989 | 110,987 | 12,688,348 | 25,376,696 | 35,352 | 0.28 |
| Dictyostelium discoideum | 19,130,167 | 19,109,897 | 0.998940 | 110,390 | 38,350,454 | 76,700,908 | 297,087 | 0.77 |
| Escherichia coli | 4,140,369 | 4,140,314 | 0.999987 | 111,011 | 8,391,694 | 16,783,388 | 19,881 | 0.24 |
| Gallus gallus | 32,512,625 | 32,507,753 | 0.999850 | 102,668 | 65,123,046 | 130,246,092 | 374,049 | 0.57 |
| Homo sapiens | 33,558,268 | 33,553,041 | 0.999844 | 69,536 | 67,180,845 | 134,361,690 | 395,264 | 0.59 |
| Methanocaldococcus jannaschii | 1,653,894 | 1,653,822 | 0.999956 | 111,010 | 3,418,726 | 6,837,452 | 15,005 | 0.44 |
| Saccharomyces cerevisiae | 8,864,206 | 8,863,487 | 0.999919 | 110,290 | 17,837,983 | 35,675,966 | 70,810 | 0.40 |
| Sulfolobus acidocaldarius | 1,975,981 | 1,975,930 | 0.999974 | 111,019 | 4,062,930 | 8,125,860 | 12,483 | 0.31 |
| Thalassiosira pseudonan | 17,333,193 | 17,331,558 | 0.999906 | 110,618 | 34,775,369 | 69,550,738 | 153,042 | 0.44 |

| |
|---|
| a |

Twins generated with seeds 1 and 3 to 6 for the five species in Figure S3a gave databases of nearly identical size, with 0.19% to 0.45% of decoys replaced by a shuffle.

#### Table S2 | Phosphosite Localization on PXD000138 Without and With the Excluded Spectra

Results of all tools without the 2,397 spectra whose own fragment ions contradict the label (upper block; the numbers used in Figure 3 and Figures S5 to S7) and with all spectra (lower block). The exclusion is described in the Supplementary Notes.

| Measure | Sites | n | Oktoberfest | PTMProphet | LuciPHOr2 | pyLucXor | AScorePro |
|---|---|---|---|---|---|---|---|
| **Without the 2,397 excluded spectra** | | | | | | | |
| Correct at an actual 1% FLR | non-adjacent | 90,229 | 70,629 | 55,472 | 53,004 | 49,283 | 30,467 |
| Correct at an actual 1% FLR | adjacent | 23,816 | 3,209 | 141 | 537 | 229 | 35 |
| Correct (actual FLR %) at own estimated 1% FLR | non-adjacent | 90,229 | 61,091 (0.35) | 33,034 (0.05) | 59,648 (1.93) | 56,499 (2.20) | 69,256 (6.62) |
| Correct (actual FLR %) at own estimated 1% FLR | adjacent | 23,816 | 1,572 (0.13) | 1,731 (5.72) | 3,921 (6.33) | 5,855 (8.42) | 8,882 (19.48) |
| Correct at an actual 5% FLR | non-adjacent | 90,229 | 80,033 | 76,118 | 67,801 | 65,213 | 64,613 |
| Correct at an actual 5% FLR | adjacent | 23,816 | 6,544 | 1,266 | 2,057 | 2,814 | 744 |
| Correct (actual FLR %) at own estimated 5% FLR | non-adjacent | 90,229 | 72,305 (1.25) | 70,454 (2.98) | 65,772 (4.01) | 62,766 (3.83) | 71,604 (7.82) |
| Correct (actual FLR %) at own estimated 5% FLR | adjacent | 23,816 | 4,072 (2.00) | 7,715 (13.30) | 7,223 (12.42) | 7,646 (11.03) | 9,723 (23.34) |
| **All spectra** | | | | | | | |
| Correct at an actual 1% FLR | non-adjacent | 90,674 | 70,566 | 55,082 | 52,580 | 49,194 | 30,404 |

| | | | | | | | |
|---|---|---|---|---|---|---|---|
| Correct at an actual 1% FLR | adjacent | 26,195 | 299 | 85 | 537 | 229 | 3 |
| Correct (actual FLR %) at own estimated 1% FLR | non-adjacent | 90,674 | 61,091 (0.36) | 33,034 (0.05) | 59,648 (1.97) | 56,499 (2.28) | 69,256 (6.73) |
| Correct (actual FLR %) at own estimated 1% FLR | adjacent | 26,195 | 1,572 (1.87) | 1,729 (6.94) | 3,924 (7.30) | 5,883 (9.84) | 8,996 (24.33) |
| Correct at an actual 5% FLR | non-adjacent | 90,674 | 79,985 | 76,025 | 67,567 | 65,028 | 64,324 |
| Correct at an actual 5% FLR | adjacent | 26,195 | 3,817 | 1,045 | 1,697 | 2,823 | 3 |
| Correct (actual FLR %) at own estimated 5% FLR | non-adjacent | 90,674 | 72,305 (1.26) | 70,446 (3.02) | 65,772 (4.11) | 62,766 (3.94) | 71,604 (7.95) |
| Correct (actual FLR %) at own estimated 5% FLR | adjacent | 26,195 | 4,076 (5.47) | 7,730 (15.19) | 7,245 (14.28) | 7,687 (12.61) | 9,869 (27.99) |

##### Table S3 | Data-Guided Quantification Settings and Normalization Variants

Settings estimated by Oktoberfest from each data set and the precursor counts and errors of the normalization variants described in the main text.

| Setting or variant | Q Exactive | Orbitrap Astral |
| --- | --- | --- |
| Fragment tolerance (massTolerance = auto) | ±10.4 to 10.7 ppm | ±11.5 to 12.1 ppm |
| MS1 tolerance (ppmTolerance = auto) | ±5.19 ppm | ±3.42 ppm |
| MBR retention time window (mbrRtWindow = auto) | 0.88 min | 0.039 min |
| Apex mass error filter (ppmFilter = auto) | ±3.8 to 3.9 ppm | ±1.3 ppm |
| Bin width of the intensity drift correction (driftBinMinutes = auto) | 0.092 min | 0.013 min |
| Intensity drift correction, no MBR | 59,551 (0.185) | 38,846 (0.191) |
| Median offset per run, no MBR | 59,551 (0.223) | 38,846 (0.199) |
| Intensity drift correction, rank-1 PSMs only, no MBR | 42,808 (0.175) | 26,783 (0.174) |
| Intensity drift correction, MBR at $q \leq 0.05$ | 76,924 (0.241) | 47,156 (0.234) |

Values in parentheses are species-weighted median absolute log2 ratio errors of precursors quantified in at least three runs. FlashLFQ defaults (10 ppm, 1.5 min) are used when fewer than 100 values can be measured.
